# Melanoma cells become more dependent upon iron-sulfur cluster assembly during metastasis to suppress immunogenicity

**DOI:** 10.64898/2026.12.12.773556

**Authors:** H. Furkan Alkan, Ruixuan Zhang, Gerik Grabowski, Tao Wei, Daniel Cassidy, Alexander Towler, Xiyue Wang, Mark H. Mannino, Angelica Freitas-Cortez, Zhiyu Zhao, Sean J. Morrison

## Abstract

We performed *in vivo* CRISPR screens to identify metabolic mechanisms that regulate melanoma cell immunogenicity during metastasis through the blood. Most metabolic genes were not more necessary for tumor formation in immunocompetent C57BL mice as compared to immunocompromised NSG mice. In contrast, *Aasdhppt* and *Ndufab1* were required for tumor formation in C57BL but not NSG mice. *Ndufab1* encodes the mitochondrial acyl carrier protein, which is post-translationally modified by Aasdhppt to promote iron-sulfur (Fe-S) cluster assembly. Melanoma cells deficient for *Aasdhppt* or *Ndufab1* were depleted for certain Fe-S cluster proteins and produced platelet-activating factor (PAF) and other inflammatory cytokines. PAF inhibition or natural killer cell depletion partially rescued tumor formation by *Aasdhppt-*deficient and *Ndufab1*-deficient cells. Fe-S cluster protein depletion was sufficient to induce inflammatory cytokine production and this could be rescued by culture in low oxygen, which restored Fe-S cluster protein levels. Consistent with Fe-S cluster protein depletion by elevated oxygen levels in the blood, some Fe-S cluster proteins were depleted in metastatic as compared to primary tumors. Moreover, genes that regulate iron uptake and Fe-S cluster assembly, including *Aasdhppt* and *Ndufab1,* were more highly expressed by melanoma cells in the blood than in primary tumors. Fe-S cluster proteins are thus depleted during metastasis through the blood, increasing melanoma cell immunogenicity and rendering metastasizing cells particularly dependent upon Fe-S cluster assembly.

**One sentence summary:** Fe-S cluster proteins are depleted in melanoma cells during metastasis through the blood, increasing immunogenicity and rendering metastasizing cells particularly dependent upon Fe-S cluster assembly to suppress the production of inflammatory factors.

---

Only rare cancer cells survive the process of metastasis (1). In some cancers, oxidative stress limits the survival of metastasizing cells (2–4) by inducing ferroptosis, a form of cell death marked by lipid peroxidation (5, 6). Cancer cells undergo reversible metabolic changes during metastasis to survive oxidative stress (2–6) and to adapt to changes in nutrient availability at sites of metastasis (7, 8). Mitochondrial function tends to increase during metastasis (9–13), despite having the potential to increase oxidative stress and ferroptosis sensitivity. This raises the possibility that mitochondrial function provides benefits to cancer cells during metastasis that outweigh the risk of ferroptosis. Indeed, cancer cells that survive oxidative stress must also evade immune effector cells (1, 14). Reduced mitochondrial function can increase the immunogenicity of cancer cells as a result of reduced mitochondrial complex 1 (15) or complex 2 (16) function and cytoplasmic release of mitochondrial DNA, leading to cGAS/STING activation (17, 18). Iron deprivation also undermines mitochondrial function and increases immunogenicity (19). Since oxygen levels, iron levels, and mitochondrial function all change as cancer cells metastasize from primary tumors through the blood, this could create new metabolic and immunologic vulnerabilities.

Here, we performed *in vivo* CRISPR screens in immunodeficient (NSG) and immunocompetent (C57BL) mice and found that *Aasdhppt* and *Ndufab1* are necessary for tumor formation in C57BL, but not in NSG mice. Loss of *Aasdhppt* or *Ndufab1* depleted Fe-S cluster proteins, increasing the production of inflammatory factors and leading to NK-cell-mediated killing. Fe-S cluster proteins are depleted in the presence of high oxygen levels (20, 21) and melanoma cells experience a dramatic increase in oxygen levels during metastasis, as they migrate from hypoxic primary tumors into the blood. Our results suggest that melanoma cells become more dependent upon Fe-S cluster assembly during metastasis through immunocompetent high oxygen environments, such as the blood.

## In vivo CRISPR screen identifies metabolic regulators of immunogenicity

We intravenously injected DsRed- and luciferase-tagged YUMM3.3 mouse melanoma cells into immunodeficient NOD/SCID/IL2Rγ-null (NSG) mice and immunocompetent C57BL mice, then collected the lungs for bioluminescence imaging (BLI) 15 minutes to 30 days later. Similar BLI signals were detected in NSG and C57BL mice 15 minutes and 1 hour after injection; however, at 4 and 24 hours after injection, the BLI signal declined in C57BL as compared to NSG mice (Figure 1a). This suggests that immune clearance of melanoma cells began within hours of extravasation into the lung and that it happened to a much greater extent in C57BL as compared to NSG mice. Two days after injection, the BLI signal began increasing in the lungs of C57BL and NSG mice, presumably reflecting the proliferation of melanoma cells that escaped immune clearance.

**Figure 1.**
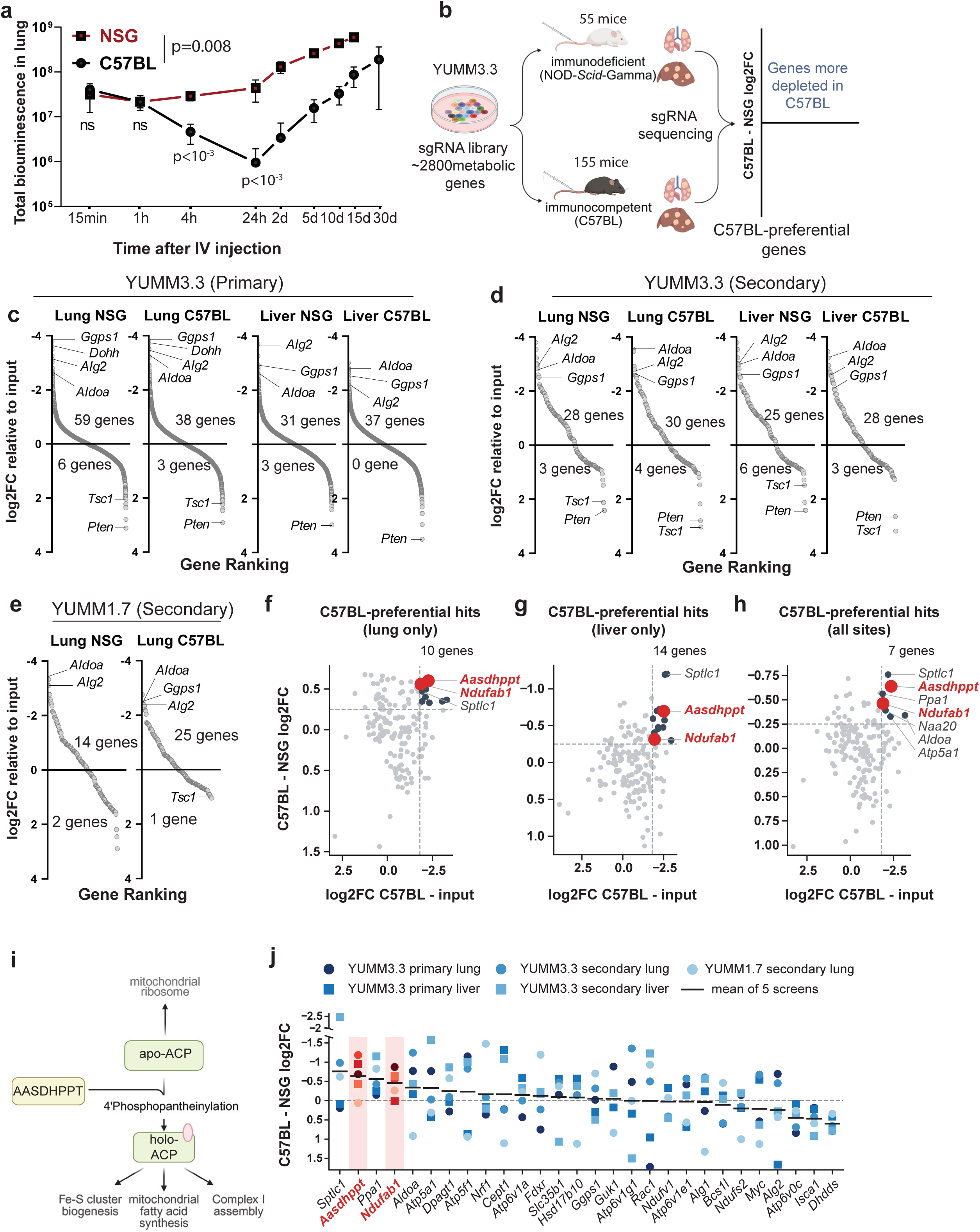
CRISPR screens found *Aasdhppt* and *Ndufab1* were consistently more essential for melanoma survival/tumorigenesis in immunocompetent C57BL mice than in immunocompromised NSG mice. **a**, 200,000 Ds-Red- and luciferase-tagged YUMM3.3 mouse melanoma cells were injected into NSG and C57BL mice. Fifteen minutes to 30 days later, we killed a subset of mice and measured bioluminescence in the lungs (one experiment with 4-10 mice per group per time point is shown, representative of two independent experiments). All data represent mean ± standard deviation. The statistical significance of differences between C57BL and NSG mice was assessed by Student’s t-tests or Mann-Whitney tests followed by Holm-Sidak’s multiple comparisons adjustments. All statistical tests were two-sided. **b**, YUMM3.3 cells transduced with sgRNAs against 2866 genes were injected intravenously into NSG or C57BL mice. Lungs and livers were collected, and sgRNAs counts were determined. Genes more essential in C57BL compared to NSG mice were selected for further investigation. n=55-155 mice per group. c-e, Log_2_-transformed fold change of sgRNA abundance in the lung or liver at the time of analysis in NSG or C57BL mice relative to input cells in primary (**c**) or secondary (YUMM3.3, d; YUMM1.7, **e**) screens. Aggregated log2 fold change of individual genes in C57BL mice relative to input (x axis) or in C57BL relative to NSG mice (y axis) for the lung. Control genes known to be essential or to be negative regulators are labelled. f-h, Average log2 fold change of individual genes in C57BL mice relative to input (x axis) or in C57BL relative to NSG mice (y axis) for the lung (**f**), liver (**g**), or both sites (**h**). Average log2 fold changes were calculated from three (**f**), two (**g**), or a total of five (**h**) independent CRISPR screens. Each dot represents a gene**. i,** AASDHPPT catalyzes the 4-phosphopanthetheinylation of the mitochondrial acyl carrier protein (ACP; NDUFAB1), which is necessary for NDUFAB1 to support Fe-S cluster assembly, mitochondrial fatty acid synthesis, and electron transport chain complex I assembly. **j,** Log2 fold changes of individual genes in C57BL as compared to NSG mice in each of the five screens. All 28 genes that were consistently depleted (fold change > 2) in C57BL mice compared input cells are shown.

To better understand the mechanisms by which melanoma cells evade the immune system during metastasis, we performed in vivo CRISPR screens in NSG and C57BL mice using an established sgRNA library that targets 2,866 metabolic genes (22). We transduced YUMM3.3 (*Braf^V600E/+^; Cdkn2^-/-^*) mouse melanoma cells with the sgRNA library, then injected them intravenously into 55 NSG and 155 C57BL mice. We harvested lungs and livers from these mice 14 to 30 days later and sequenced sgRNAs in the melanoma cells that survived (Figure 1b). sgRNAs against genes necessary for cell survival or metastasis should be depleted relative to input cells, while sgRNAs against genes that negatively regulate survival or proliferation should be enriched. Consistent with these expectations, sgRNAs against genes commonly essential for survival, including *Geranylgeranyl diphosphate synthase 1* (*Ggps1*), *Aldolase, fructose-bisphosphate A* (*Aldoa*), and *Alpha-1,3/1,6-mannosyltransferase* (*Alg2*) (23–26), were depleted in the lungs and livers of C57BL and NSG mice relative to input cells (Figure 1c). Conversely, sgRNAs against *Tuberous sclerosis complex 1* (*Tsc1*) and *Phosphatase and tensin homolog* (*Pten*) were enriched in the lungs of C57BL and NSG mice (Figure 1c). sgRNAs against *Deoxyhypusine hydroxylase* (*Dohh*), which is necessary for lung metastasis (27), were depleted in the lungs of C57BL and NSG mice (Figure 1c; Extended Data Table 1). In the primary screen, sgRNAs against 31 to 59 genes were depleted, and 0 to 6 genes were enriched in the lungs and/or livers of NSG or C57BL mice as compared to input cells (FDR<0.25 and log2 fold change ≥ 1.5; Figure 1c). Some sgRNAs were preferentially depleted in NSG mice while others were preferentially depleted in C57BL mice (Extended Data Table 1).

We performed secondary screens in YUMM3.3 and YUMM1.7 (*Braf^V600E/+^,Pten^-/-^,Cdkn2^-/-^*) melanomas using sgRNAs against 160 genes that showed evidence of enrichment or depletion relative to input in the primary screens. *Ggps1*, *Aldoa*, and *Alg2* were again depleted in the lungs and livers of both C57BL and NSG mice relative to input cells, while *Tsc1* and *Pten* were enriched in the lungs and livers of C57BL and NSG mice relative to input cells (Figure 1d, e). sgRNAs against 10 and 14 genes were more depleted in the lungs (Figure 1f) and livers (Figure 1g) of C57BL as compared to NSG mice: at least 3.5-fold depleted in C57BL mice as compared to input cells and at least 1.3-fold depleted in C57BL as compared to NSG mice. Seven of these genes were consistently more depleted in C57BL as compared to NSG mice in both sites (Figure 1h). sgRNAs against *Serine palmitoyltransferase long chain base subunit 1 (Sptlc1)* were consistently more depleted in C57BL as compared to NSG mice, consistent with its ability to reduce cancer cell immunogenicity (28). Two of the seven genes that were consistently more necessary for tumor formation after intravenous injection in C57BL as compared to NSG mice act in the same pathway: *Aminoadipate-semialdehyde dehydrogenase-phosphopantetheinyl transferase* (*Aasdhppt*) and *NADH:ubiquinone oxidoreductase subunit AB1* (*Ndufab1*) (Figure 1i). *Ndufab1* encodes the Mitochondrial acyl carrier protein (ACP). AASDHPPT catalyzes the 4’-phosphopantetheinylation (4’-PP) of ACP, a post-translational modification that only six mammalian proteins have been shown to undergo (29–32). The 4’-phosphopantetheinylation of ACP is necessary for ACP to promote the assembly of electron transport chain complex 1 and to enable mitochondrial fatty acid synthesis and Fe-S cluster assembly (30, 31, 33, 34) (Figure 1i). *Aasdhppt* and *Ndufab1* were among the genes that were most consistently and preferentially required for metastatic tumor formation in C57BL as compared to NSG mice across five screens (Figure 1j).

## AASDHPPT and ACP (encoded by *Ndufab1*) suppress immunogenicity in melanoma cells

To begin to explore whether *Aasdhppt* and *Ndufab1* suppress melanoma cell immunogenicity during metastasis, we compared their codependent genes in DepMap (23, 24). We found that *AASDHPPT* and *NDUFAB1* share 33% of their top 100 codependency genes. The co-dependent genes give rise to proteins that regulate mitochondrial translation, Fe-S cluster assembly, and mitochondrial gene expression (Figure 2a). To our knowledge, neither *Aasdhppt* nor *Ndufab1* has been shown to regulate cancer cell immunogenicity.

**Figure 2.**
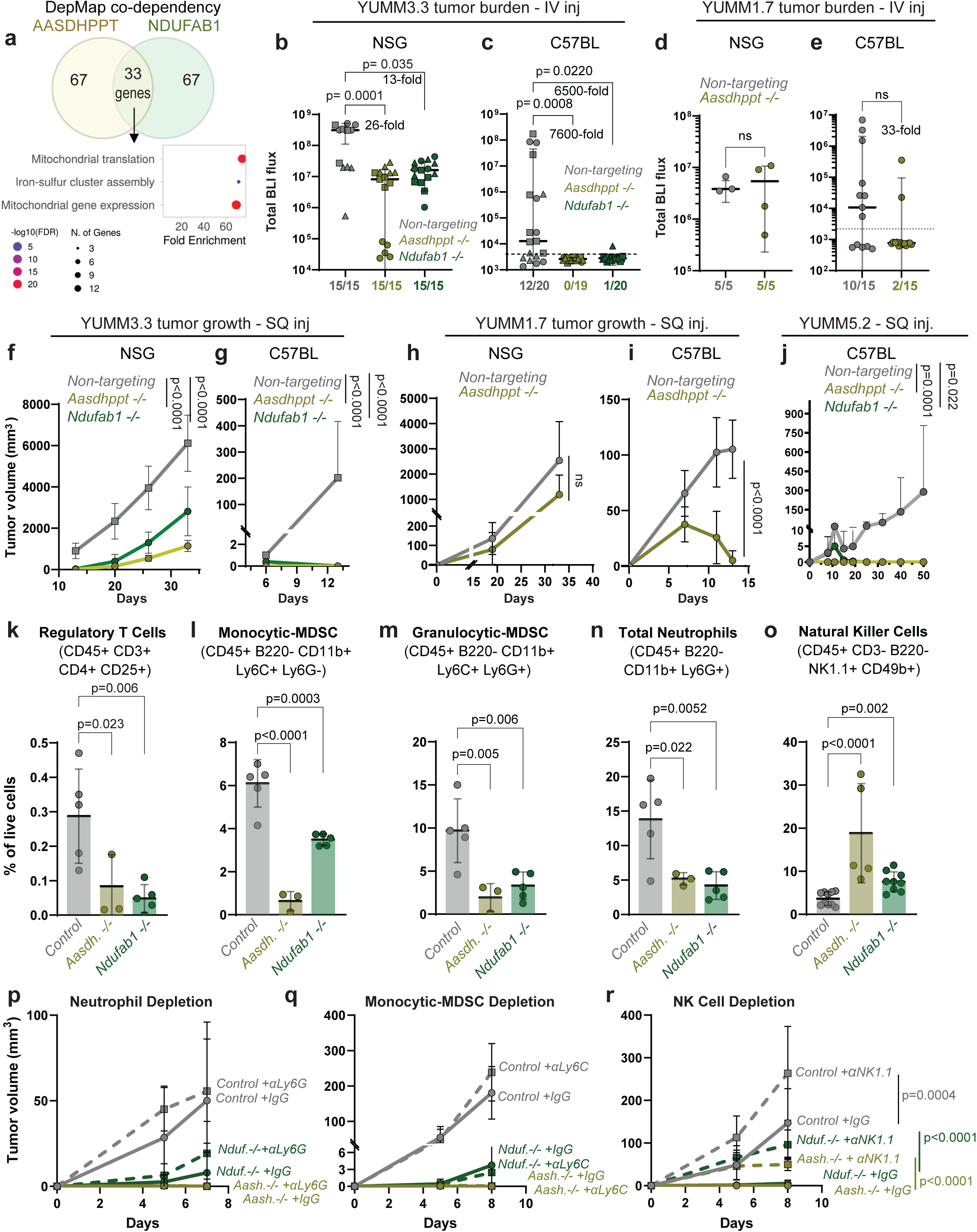
*Aasdhppt*- and *Ndufab1*-deficient melanoma cells form tumors in NSG mice but rarely in C57BL mice and have increased NK cell infiltration. **a,** The top 100 Depmap.org co-dependency genes for AASDHPPT and NDUFAB1 along with Kyoto Encyclopedia of Genes and Genomes (KEGG) pathway enrichment analysis on the 33 genes that were common co-dependencies of AASDHPPT and NDUFAB1. b-e, NSG (**b, d**) or C57BL (**c, e**) mice were intravenously injected with *Aasdhppt*-deficient, *Ndufab1*-deficient, or control YUMM3.3 (**b, c**) or YUMM1.7 (**d, e**) melanoma cells. The fraction of mice that formed tumors is indicated on the x-axis and overall cancer burden (total bioluminescence flux from visceral organs) is indicated on the y-axis (each panel reflects data from one representative experiment with 1-3 independently targeted lines and 3 to 20 mice per genotype, results are representative of two or three independent experiments per panel). f-j, Subcutaneous tumor volume in NSG (**f, h**) or C57BL (**g, i, j**) mice that were injected subcutaneously with *Aasdhppt*-deficient, *Ndufab1*-deficient, or control YUMM3.3 (**f, g**), YUMM1.7 (**h, i**) or YUMM5.2 (**j**) melanoma cells (each panel reflects data from one representative experiment with 1 clone and 5 to 10 mice per genotype; similar results were obtained with 3 clones per genotype in three independent experiments for YUMM3.3). **k-o**, The percentage of live cells that were regulatory T cells (**k**), monocytic-MDSCs (**l**), granulocytic-MDSCs (**m**), neutrophils (**n**), or NK cells (**o**) in subcutaneous tumors formed by *Aasdhppt*-deficient, *Ndufab1*-deficient, or control YUMM3.3 cells in C57BL mice (data are from 2-3 independent experiments, with a total of 3-10 mice per genotype). **p-r**, We depleted neutrophils (**p**), monocytic-MDSCs (**q**), or NK cells (**r**) in C57BL mice by injecting anti-Ly6G (**p**), anti-Ly6C (**q**), or anti-NK1.1 (r) antibodies, respectively, before injecting *Aasdhppt*-deficient, *Ndufab1*-deficient, or control YUMM3.3 cells subcutaneously and monitoring tumor growth over time (data are from one experiment, with 9-10 mice per genotype; the partial rescue of *Aasdhppt*-deficient and *Ndufab1*-deficient tumor growth after NK cell depletion was confirmed in an independent experiment in which the melanoma cells were injected intravenously in Extended Data Figure 3n). Each dot represents a different mouse (b-e and k-o). Data represent mean (f-o) or median (b-e) ± standard deviation. Statistical significance was assessed using Kruskal-Wallis tests with Dunn’s multiple comparisons adjustments (**b** and **c**), Mann-Whitney tests with Holm-Sidak’s multiple comparisons adjustments (**d** and **e**), non-parametric longitudinal data (nparLD) tests with Benjamini-Hochberg’s multiple comparisons adjustments (**f–j** and **p–r**), or one-way ANOVAs followed by Dunnett’s multiple comparisons adjustments (**k– o**). All statistical tests were two-sided.

To study AASDHPPT and ACP function in melanoma cells, we used CRISPR to generate *Aasdhppt*-deficient and *Ndufab1*-deficient YUMM3.3 cells. In each case, we deleted portions of exon 1 or exon 2, causing early frameshifts that would be expected to cause a severe loss of AASDHPPT or ACP function (Extended Data Fig. 1a and 1b). For each line, we obtained three control clones transiently transfected with Cas9 and non-targeting control sgRNA as well as three independently targeted *Aasdhppt*-deficient clones and three independently targeted *Ndufab1*-deficient clones. Western blotting showed that each of the *Aasdhppt*-deficient and *Ndufab1*-deficient clones lacked the targeted protein (Extended Data Fig. 1c). Consistent with prior studies (30, 31), the *Aasdhppt*-deficient and *Ndufab1*-deficient lines showed defects in mitochondrial function, including reduced oxygen consumption (Extended Data Fig. 2a) and reduced protein lipoylation (Extended Data Fig. 2b) relative to control cells. The *Aasdhppt*-deficient and *Ndufab1*-deficient lines did not significantly differ from control cells in terms of mitochondrial mass (Extended Data Fig. 2c) but did have lower mitochondrial DNA content (Extended Data Fig. 2d). *Aasdhppt*-deficient and *Ndufab1*-deficient melanoma cells survived and proliferated in culture, but at a significantly lower rate as compared to control cells (Extended Data Fig. 2e).

We could not explain the proliferation defects in *Aasdhppt*-deficient and *Ndufab1*-deficient cells based on changes in reactive oxygen species (ROS). Cultured *Aasdhppt*-deficient and *Ndufab1*-deficient cells exhibited modest increases in CellRox Green (which detects nuclear and mitochondrial ROS according to the manufacturer; Extended data Fig 2f) and BODIPY C11 (lipid ROS (35); Extended data Fig 2g) staining as compared to control cells, but no difference in CellRox DeepRed staining (cytoplasmic ROS; Extended data Fig 2h). Treatment with liproxstatin or ferrostatin, radical-trapping antioxidants that inhibit ferroptosis (35, 36), did not rescue the proliferation of *Aasdhppt*-deficient cells and only slightly rescued the proliferation of *Ndufab1*-deficient cells (Extended Data Fig. 2i and 2j).

To assess the functions of AASDHPPT and ACP in vivo, we intravenously injected three independently targeted *Aasdhppt*-deficient or *Ndufab1*-deficient YUMM3.3 clones along with non-targeting sgRNA control cells into NSG and C57BL mice. Consistent with the reduced proliferation of mutant cells in culture, the *Aasdhppt*-deficient and *Ndufab1*-deficient cells formed tumors after intravenous injection into NSG mice, but overall tumor burden was significantly (13 to 26-fold) lower by bioluminescence imaging as compared to mice injected with control cells (Figure 2b). In C57BL mice, the *Aasdhppt*-deficient and *Ndufab1*-deficient cells exhibited a much more severe phenotype, rarely forming macroscopic tumors: 6500 to 7600-fold lower bioluminescence imaging signal than in mice injected with control cells (Figure 2c, Extended data 2k-n). We observed similar results with *Aasdhppt*-depleted and control YUMM1.7 cells, which did not significantly differ in tumor formation after intravenous injection into NSG mice (Figure 2d) but the *Aasdhppt*-deficient cells rarely formed tumors in C57BL mice (Figure 2e).

We also injected *Aasdhppt*-deficient and *Ndufab1*-deficient YUMM3.3 cells subcutaneously. In NSG mice, the *Aasdhppt*-deficient and *Ndufab1*-deficient cells formed subcutaneous tumors, but they were smaller than control tumors (Figure 2f). In C57BL mice, control cells readily formed subcutaneous tumors (Figure 2g). The *Aasdhppt*-deficient and *Ndufab1*-deficient cells sometimes formed nodules at the injection site that were palpable a week after injection but even in those cases, they regressed and were no longer detected 13 days after injection (Figure 2g). Similar results were observed with YUMM1.7 and YUMM5.2 cells (Figure 2h-j). These data suggested that *Aasdhppt*-deficient and *Ndufab1*-deficient cells were more immunogenic than control cells.

## NK cells limit tumorigenesis by *Aasdhppt*-deficient and *Ndufab1*-deficient cells

We subcutaneously injected large numbers of YUMM3.3 cells (500,000 to 3,000,000 cells per injection) into C57BL mice and collected nodules 8 days later, before they regressed. We did not observe consistent, statistically significant differences between *Aasdhppt*-deficient and *Ndufab1*-deficient tumors as compared to control tumors in the frequencies of CD3^+^ T cells, CD8^+^ T cells, B220^+^ B cells, CD11b^+^F4/80^+^ macrophages, or CD11b^+^CD11c^+^ dendritic cells (Extended Data Figure 3e-j; the markers used to identify each immune cell type are shown in Extended Data Table 2 and the flow cytometry gates are in Extended Data Figure 3a-d). There was a trend toward lower levels of CD4^+^ T cells and B cells in *Aasdhppt*-deficient and *Ndufab1*-deficient tumors (Extended Data Figure 3f). The *Aasdhppt*-deficient and *Ndufab1*-deficient tumors did have significantly lower frequencies of CD3^+^CD4^+^CD25^+^ regulatory T cells (Figure 2k), monocytic myeloid-derived suppressor cells (Figure 2l), granulocytic myeloid-derived suppressor cells (Figure 2m), and neutrophils (Figure 2n) as compared to control tumors. Finally, the *Aasdhppt*-deficient and *Ndufab1*-deficient tumors had significantly higher frequencies of NK cells as compared to control tumors (Figure 2o). These data raised the possibility that the reduced growth of *Aasdhppt*-deficient and *Ndufab1*-deficient as compared to control tumors was driven by increased NK cell infiltration and/or reduced infiltration of regulatory T cells or myeloid-derived suppressor cells.

To test this, we depleted immune cells by injecting antibodies into C57BL mice 2 days prior to melanoma cell injection, on the day of melanoma cell injection, and every 3 days later. Mice treated with anti-Ly6G antibody had fewer splenic neutrophils as compared to mice administered isotype control antibody (Extended Data Figure 3k), but this did not significantly affect the growth of *Aasdhppt*-deficient, *Ndufab1*-deficient, or control tumors (Figure 2p). Mice treated with anti-Ly6C antibody had substantially fewer myeloid-derived suppressor cells in tumors (Extended Data Figure 3l), but this also did not significantly affect the growth of *Aasdhppt*-deficient, *Ndufab1*-deficient, or control tumors (Figure 2q). Finally, mice treated with anti-NK1.1 antibody had fewer NK cells in tumors than mice treated with isotype control antibody (Extended Data Figure 3m). This did significantly increase the growth of *Aasdhppt*-deficient, *Ndufab1*-deficient, and control tumors (Figure 2r, Extended Data Figure 3n). *Aasdhppt*-deficient and *Ndufab1*-deficient cells did not form tumors in C57BL mice treated with control antibody but did form tumors in NK cell-depleted mice. Moreover, co-culture of *Aasdhppt*-deficient, *Ndufab1*-deficient and control cells with splenic NK cells led to increased killing of *Aasdhppt*-deficient and *Ndufab1*-deficient cells as compared to control cells (Extended Data Figure 4a). NK cells thus contributed to the failure of *Aasdhppt*-deficient and *Ndufab1*-deficient cells to form tumors in immunocompetent mice.

Mitochondrial dysfunction can increase the immunogenicity of cancer cells by promoting the release of mitochondrial DNA (mtDNA) into the cytoplasm, which activates cGAS-STING and type I interferon (17, 18), or by increasing major histocompatibility complex 1 gene expression (15), each leading to T cell-mediated immune responses. H-2KB and beta-2 microglobulin (B2M), two gene products whose transcription increases upon mitochondrial dysfunction (15), were not consistently altered in *Aasdhppt*-deficient or *Ndufab1*-deficient as compared to control cells (Extended Data Figure 4b and 4c). We also depleted T cells from C57BL mice by treating them with anti-CD3 antibody (Extended Data Figure 4d) but this did not rescue tumor formation by *Aasdhppt*-deficient or *Ndufab1*-deficient cells (Extended Data Figure 4e). T cell depletion only promoted the growth of *Aasdhppt*-deficient and Ndufab1-*deficient* tumors when combined with NK cell depletion (Extended Data Figure 4f). NK cells thus inhibit tumor initiation by *Aasdhppt*-deficient and *Ndufab1*-deficient cells but T cells contribute to tumor regression at later stages.

To test if *Aasdhppt* or *Ndufab1* deficiency activated cGAS-STING signaling, we performed western blots for phosphorylated STING and TANK-binding kinase 1 (TBK1). Neither *Aasdhppt*-deficient nor *Ndufab1*-deficient melanoma cells exhibited increased levels of pSTING or pTBK1 as compared to control cells (Extended Data Figure 4g). This suggests that there was not more cGAS-STING signaling in *Aasdhppt-* or *Ndufab1*-deficient as compared to control melanomas (37). Nonetheless, we also tested if STING signaling was necessary for the increased immunogenicity of *Aasdhppt*-deficient and *Ndufab1*-deficient cells. We cultured these cells with a STING antagonist (1µM H-151) for 2 days, injected the cells subcutaneously into C57BL mice, and then treated the mice daily with 8mg/kg H-151, a dose that strongly inhibits STING signaling in mice (38). H-151 treatment did not significantly alter the growth of subcutaneous tumors from *Aasdhppt*-deficient, *Ndufab1*-deficient or control cells (Extended Data Figure 4h). While control cells continued to form tumors in the presence of H-151, *Aasdhppt*-deficient and *Ndufab1*-deficient cells did not. This suggests that the increased immunogenicity of *Aasdhppt-* and *Ndufab1*-deficient cells did not depend upon STING signaling.

## Increased PAF levels in *Aasdhppt*-deficient and *Ndufab1*-deficient cells

RNA sequencing revealed consistent changes in the expression of genes that regulate choline metabolism in *Aasdhppt*-deficient and *Ndufab1*-deficient as compared to control cells. Several genes that encode proteins that would be expected to increase choline levels by promoting choline uptake or glycerophospholipid breakdown, were increased in expression in *Aasdhppt*-deficient and *Ndufab1*-deficient as compared to control cells (Figure 3a). Several other genes that encode proteins that would be expected to decrease choline levels by promoting phospholipid synthesis or mitochondrial choline consumption, were reduced in expression in *Aasdhppt*-deficient and *Ndufab1*-deficient as compared to control cells (Figure 3b). The gene expression profiling thus suggested that choline intermediates were likely to be enriched in *Aasdhppt*-deficient and *Ndufab1*-deficient as compared to control cells.

**Figure 3.**
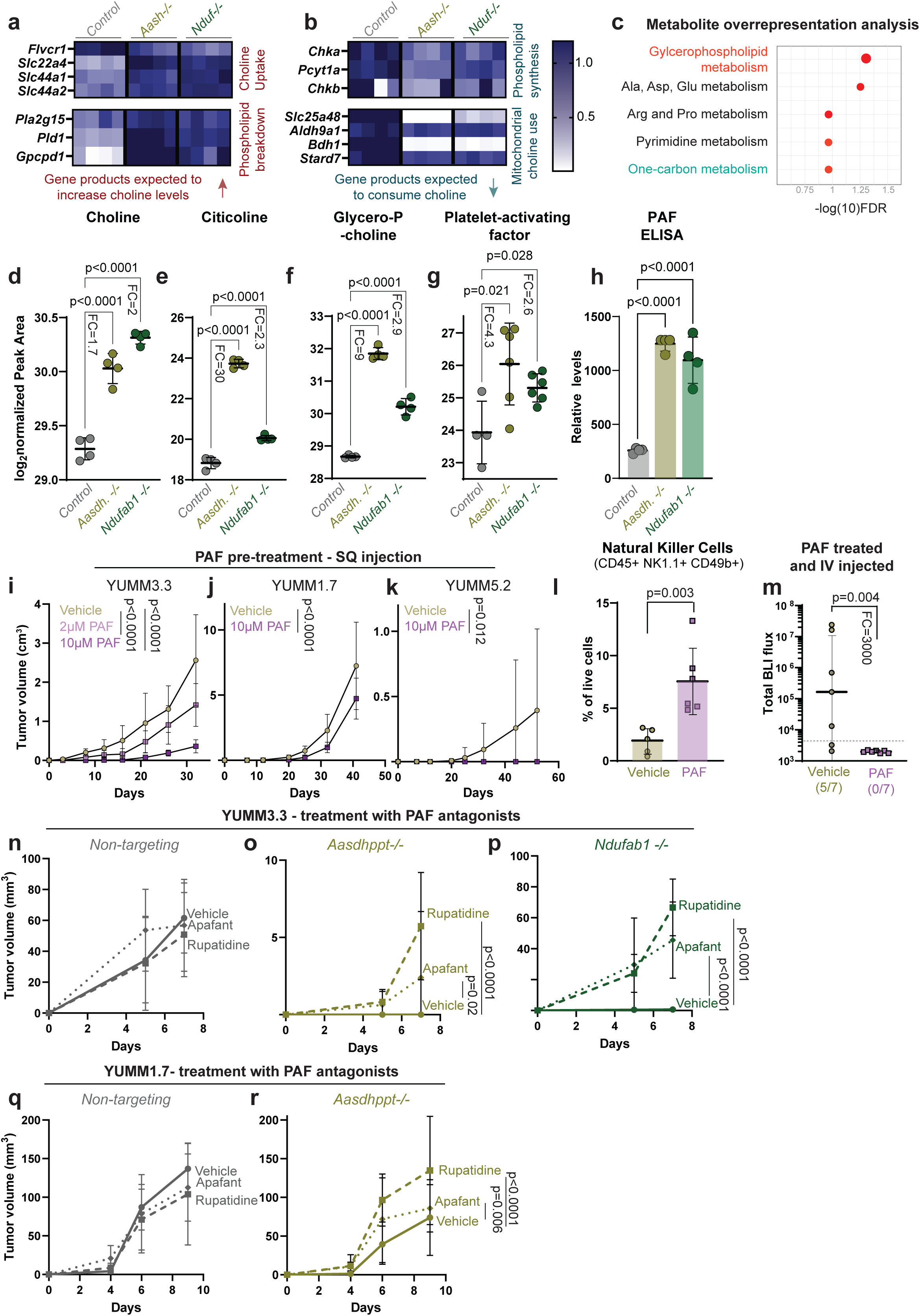
PAF accumulates in *Aasdhppt*-deficient and *Ndufab1*-deficient as compared to control melanoma cells, promoting NK cell infiltration and inhibiting tumorigenesis by the mutant cells in C57BL mice, whereas PAF inhibition partially rescues their growth. **a-b**, Heatmap of genes that would be expected to increase choline levels (choline uptake, phospholipid breakdown; **a**) and genes that would be expected to reduce choline levels (phospholipid synthesis and mitochondrial choline use; **b**) in cultured *Aasdhppt*-deficient, *Ndufab1*-deficient and control YUMM3.3 (normalized read counts) cells. **c**, Untargeted metabolomic analysis of *Aasdhppt*-deficient, *Ndufab1*-deficient, and control YUMM3.3 cells: metabolite set over-representation analysis was performed on metabolites that were significantly (FDR ≤ 0.05) and consistently increased or decreased in both *Aasdhppt*-deficient and *Ndufab1*-deficient as compared to control cells. **d-g**, Relative abundance of individual choline species from the metabolomic analysis (panels **c-f** are from one experiment with 4 cultures per genotype; panel g is from one experiment with 4-6 cultures per genotype, both are representative of 3 independent experiments performed using 2 to 3 clones per genotype). h, PAF levels in *Aasdhppt*-deficient, *Ndufab1*-deficient, and control cells by ELISA analysis (one experiment with 4 cultures per genotype, representative of two independent experiments). i-k, Growth of tumors formed by parental YUMM3.3 (**i**), YUMM1.7 (**j**), or YUMM5.2 (**k**) cells that were cultured in PBS (Vehicle), 2µM PAF, or 10µM PAF for 48 hours, then injected subcutaneously into C57BL mice (data represent one experiment per YUMM line with 9-10 mice per treatment per experiment; data are representative of a second independent experiment performed with YUMM3.3 cells). **l,** PBS (Vehicle) or PAF-pretreated YUMM3.3 cells were injected subcutaneously into C57BL mice, then tumors were harvested 7-9 days later, and the percentage of live cells that were NK cells was assessed by flow cytometry (data are from one experiment with 5-6 mice per treatment, representative of two independent experiments). **m,** Parental YUMM3.3 cells were cultured with vehicle (PBS) or PAF for 48 hours and then injected intravenously into C57BL mice. The fraction of mice that formed tumors is indicated on the x-axis and overall cancer burden (total bioluminescence flux from visceral organs) is indicated on the y-axis (data are from one experiment with 7 mice per treatment. **n-r,** *Aasdhppt*-deficient, *Ndufab1*-deficient, and control YUMM3.3 or YUMM1.7 mouse melanoma cells were injected subcutaneously into C57BL mice that received daily intraperitoneal injections of vehicle (DMSO), Apafant, or Rupatidine. Apafant and Rupatidine inhibit the binding of PAF to PAF receptor (each panel reflects one experiment with 5-10 mice per treatment; YUMM3.3 results are representative of 2 independent experiments). Each dot represents a different mouse (d-h, l, and m). Data represent mean (d-l and n-r) or median (m) ± standard deviation. Statistical significance was assessed using generalized linear modeling followed by Wald tests and Benjamini-Hochberg’s multiple comparisons adjustments (**a-b**, **d–g**), one-way ANOVA followed by Dunnett’s multiple comparisons adjustment (**h**), nparLD followed by Benjamini-Hochberg’s multiple comparisons adjustments (**i–k** and **n–r**), a Student’s *t*-test (**l**), or a Mann-Whitney test (**m**). All statistical tests were two-sided.

To test this, we performed untargeted metabolomic analysis on *Aasdhppt*-deficient, *Ndufab1*-deficient, and control melanoma cells, detecting 190-204 metabolites above background in each specimen (Extended Data Table 3). Consistent with the defects in mitochondrial function in *Aasdhppt*-deficient and *Ndufab1*-deficient cells, tricarboxylic acid cycle intermediates such as fumarate and malate, and amino acids such as alanine, were depleted in *Aasdhppt*-deficient and *Ndufab1*-deficient cells as compared to control cells (Figure 3c; Extended Data Figure 5a-c). Conversely, some intermediates related to one-carbon metabolism, including methionine, S-adenosylmethionine (SAM), and S-adenosylhomocysteine (SAH) (Extended Data Figure 5d-f) and metabolites related to glycerophospholipid metabolism, including choline, citicoline, and glycerophosphocholine (Figure 3d-e), accumulated in *Aasdhppt*-deficient and *Ndufab1*-deficient as compared to control cells.

As we considered whether these changes in metabolite levels might be linked to the increased immunogenicity of *Aasdhppt*-deficient and *Ndufab1*-deficient melanoma cells, we realized that choline and citicoline are precursors for platelet-activating factor (PAF; acetyl-glyceryl-ether-phosphorylcholine; Extended Data Figure 5g), a phospholipid that can promote inflammation (39, 40). By both mass spectrometry and ELISA analysis, PAF levels were significantly higher in *Aasdhppt*-deficient and *Ndufab1*-deficient as compared to control cells (Figure 5g and 5h). PAF is made by some cancer cells (40–42), but to our knowledge, it has not been shown to increase cancer cell immunogenicity. PAF can promote cancer cell proliferation and migration in culture (41, 43, 44), as well as metastasis in vivo (42), but it has context-dependent effects on immune cells. It can cause inflammation in normal tissues by promoting the recruitment and activation of natural killer (NK) cells (40, 45, 46). However, PAF can also create an immunosuppressive environment within tumors (47, 48) by promoting the generation of immunosuppressive neutrophils (49). PAF is thus generally regarded as promoting cancer progression even though it can increase inflammation in normal tissues.

To test the effect of PAF on melanoma cells in culture, we treated YUMM3.3 melanoma cells with PAF or vehicle control in culture for 48 hours and then replated the cells into secondary cultures (1 cell per well). Around 15% of cells formed colonies, irrespective of whether they were pre-treated with PAF or vehicle (Extended Data Figure 5h). We detected little or no effect of PAF on the survival or proliferation of melanoma cells in culture (Extended Data Figure 5i-k).

To test if PAF increased the immunogenicity of melanoma cells, we subcutaneously injected C57BL mice with YUMM cells that had been pre-treated with PAF or vehicle for 48 hours. In all three melanomas (YUMM1.7, YUMM3.3, and YUMM5.2), the PAF-pre-treated cells formed tumors that grew significantly more slowly than the control cells (Figure 3i-k). The tumors that arose from PAF-pre-treated cells also contained more NK cells as compared to tumors formed by control cells (Figure 3l). We also intravenously injected PAF- or vehicle-pretreated melanoma cells into C57BL mice. Most injections of vehicle-treated cells formed tumors (5 of 7), but injections of PAF-treated cells did not (0 of 7) (Figure 3m). Finally, subcutaneous tumors injected daily with PAF in C57BL mice grew more slowly than vehicle-treated tumors (Extended Data Figure 5l). PAF treatment thus increased NK cell infiltration and reduced tumor growth.

To test if the increased PAF levels in *Aasdhppt*-deficient and *Ndufab1*-deficient melanomas contributed to their slower growth as compared to control melanomas, we treated these cells with Rupatidine or Apafant, clinical-grade inhibitors that block PAF binding to PAF receptor (50, 51) for 2 days, injected the cells subcutaneously into C57BL mice, and then treated the mice daily with the same inhibitors. Treatment with Rupatidine or Apafant did not significantly alter the growth of YUMM1.7 or YUMM3.3 control melanomas (Figure 3n and 3q) but did significantly increase the growth of *Aasdhppt*-deficient and *Ndufab1*-deficient melanomas (Figure 4o, 4p and 4r). Therefore, the elevated levels of PAF in *Aasdhppt*-deficient and *Ndufab1*-deficient melanomas contributed to their slower growth.

**Figure 4.**
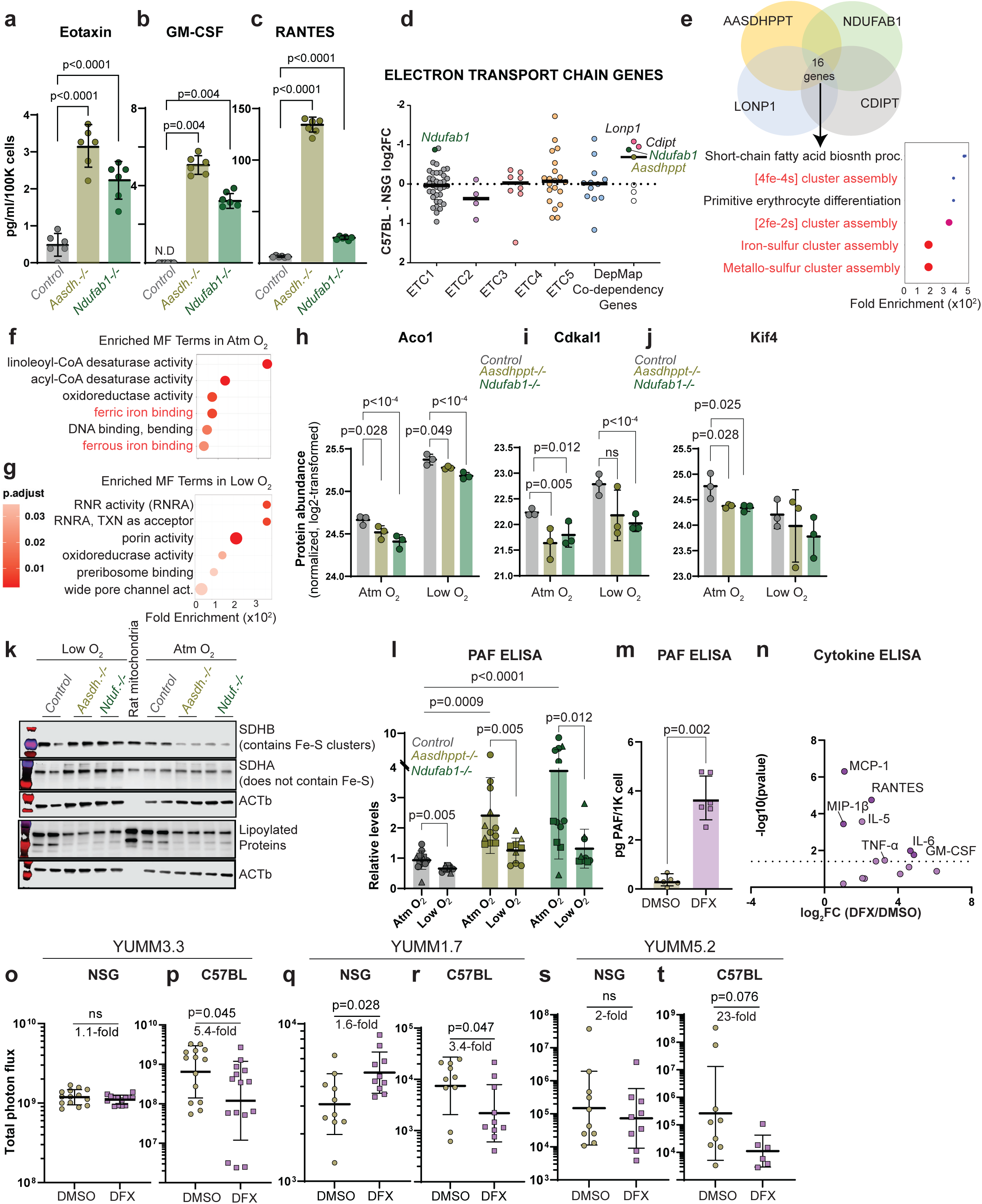
*Aasdhppt* or *Ndufab1* deficiency depletes Fe-S cluster proteins, and culture in low oxygen reduces the production of pro-inflammatory factors. **a-c**, Cytokine levels were assessed by ELISA analysis in the medium from *Aasdhppt*-deficient, *Ndufab1*-deficient, and control YUMM3.3 cells cultured in atmospheric oxygen (data are from one experiment with 6 cultures per genotype, representative of at least two independent experiments). **d,** Primary CRISPR screen (Figure 1b) results for genes that encode components of electron transport chain complex 1 (ETC1), ETC2, ETC3, ETC4, ETC5, or DepMep *Aasdhppt*/*Ndufab1* co-dependency genes. For each gene, the log_2_-transformed fold change of sgRNA abundance in the lung relative to input cells, was calculated and then NSG log_2_ fold-change was subtracted from C57BL log_2_ fold-change. Negative values indicate genes were more essential in C57BL as compared to NSG mice. **e,** KEGG pathway enrichment analysis performed on the 16 genes that were common DepMap co-dependencies of all four genes from the CRISPR screen that were preferentially required in C57BL as compared to NSG mice (*Aasdhppt*, *Ndufab1*, *Lonp1*, and *Cdipt*) suggested that all four genes regulate Fe-S cluster assembly. **f, g,** Proteomic analysis was performed on *Aasdhppt*-deficient, *Ndufab1*-deficient, or control YUMM3.3 cells cultured in atmospheric oxygen or low oxygen and then GO term pathway enrichment analysis was performed on proteins that were consistently and significantly (FDR ≤ 0.05) increased or decreased (fold change ≥ 1.5) in both *Aasdhppt*-deficient and *Ndufab1*-deficient as compared to control cells (one experiment with 3 cultures per genotype). **h-j,** Relative abundance of individual proteins from the proteomic analysis in panels (**f-g**) in *Aasdhppt*-deficient, *Ndufab1*-deficient, or control YUMM3.3 cells cultured in atmospheric oxygen or low oxygen. Protein abundance values were normalized and log_2_-transformed. **k,** Western blots showing the levels of SDHA, SDHB, βActin (ACTb), or lipoylated proteins in *Aasdhppt*-deficient, *Ndufab1*-deficient, or non-targeted control YUMM3.3 cells cultured in low oxygen or atmospheric oxygen (data are representative of 2-3 independent experiments; each lane contains an independently-targeted clone). **l**, The levels of PAF were assessed by ELISA analysis in the culture medium from *Aasdhppt*-deficient, *Ndufab1*-deficient, and control YUMM3.3 cells cultured in atmospheric oxygen or low oxygen (data are from 3 independent experiments with a total of three independently targeted clones and 9-12 cultures per genotype per condition). **m,** PAF levels by ELISA analysis in the culture medium from parental YUMM3.3 cells treated for 2 days with deferasirox (DFX) versus vehicle (DMSO). **n,** Fold-change of cytokine levels in the culture medium from parental YUMM3.3 cells treated for 2 days with deferasirox (DFX) versus vehicle (DMSO) (data in panels **m** and **n** are from one experiment with 6 cultures per treatment, representative of at least two independent experiments). **o-t,** NSG (**o, q, s**) or C57BL (**p, r, t**) mice were intravenously injected with YUMM3.3 (**o, p**), YUMM1.7 (**q, r**), or YUMM5.2 (**s, t**) melanoma cells that were pre-treated in culture with DMSO or DFX for 30 minutes before injection. Overall cancer burden measured by total bioluminescence from visceral organs is indicated on the y-axis (each panel reflects data from one (**q, r, s, t**) or two (**o, p**) independent experiments with a total of 6-15 mice per treatment. Each dot represents a different mouse (a-c, h-j, l-m, and o-t). Data represent mean ± standard deviation (a-c, h-j, and l-t). Statistical significance was assessed using one-way ANOVA followed by Dunnett’s or Kruskal-Wallis tests followed by Dunn’s multiple comparisons adjustments (**a–c**), generalized linear modeling followed by Wald tests and Benjamini-Hochberg’s multiple comparisons adjustments (**h–j**), Mann-Whitney tests followed by Holm-Sidak’s multiple comparisons adjustments, or Kruskal-Wallis tests followed by Dunn’s multiple comparisons adjustments (**l**), a Mann-Whitney test (**m**), or Mann-Whitney (**o**, **p**, **s**, and **t**) or Student’s *t*-tests (**q** and **r**) followed by Holm-Sidak’s multiple comparisons adjustments. All statistical tests were two-sided.

Since PAF inhibition did not completely rescue the growth of *Aasdhppt*-deficient and *Ndufab1*-deficient melanomas, we tested whether they also produce higher levels of other inflammatory factors. We cultured *Aasdhppt*-deficient, *Ndufab1*-deficient, and control YUMM3.3 cells and performed ELISA analysis on 23 inflammatory cytokines in the culture medium. Several inflammatory cytokines were present at significantly higher levels in the medium from *Aasdhppt*-deficient and *Ndufab1*-deficient cells as compared to control cells. These included Eotaxin, Granulocyte-Macrophage Colony-Stimulating Factor (GM-CSF), and Regulated on Activation, Normal T Cell Expressed and Secreted (RANTES, CCL5) (Figure 4a-c). Other inflammatory cytokines were increased in *Aasdhppt*-deficient and/or *Ndufab1*-deficient cultures to a more limited extent (Extended Data Figure 5m). These data raised the possibility that a combination of inflammatory factors, including PAF, contributes to the increased immunogenicity of *Aasdhppt*-deficient and *Ndufab1*-deficient melanomas.

## Fe-S cluster protein depletion promotes the expression of inflammatory factors

To better understand the mechanism by which *Aasdhppt* deficiency and *Ndufab1*-deficiency promoted the expression of inflammatory factors, we first tested if this was caused by reduced mitochondrial respiration. We treated melanoma-bearing mice with IACS-010759, an ETC complex 1 inhibitor (52). This did not phenocopy deficiency for *Aasdhppt* or *Ndufab1* as IACS-010759 treatment did not prevent tumor formation in C57BL mice (Extended Data Figure 6a). Moreover, transfection of *Aasdhppt*-deficient and *Ndufab1*-deficient melanoma cells with the yeast ETC protein, NDI1 (53, 54), rescued basal oxygen consumption by *Aasdhppt*-deficient and *Ndufab1*-deficient cells (Extended Data Figure 6b), but not the growth of tumors in NSG or C57BL mice (Extended Data Figure 6c and 6d). It is hard to interpret this because NDI1 is a yeast protein that promoted the regression of control tumors in C57BL but not NSG mice (Extended Data Figure 6d). However, NDI1 over-expression also did not consistently reduce PAF levels (Extended Data Figure 6e), choline derivatives (Extended Data Figure 6f), or other inflammatory cytokines (Extended Data Figure 6g). This suggested that *Aasdhppt* deficiency and *Ndufab1* deficiency altered the immunogenicity of melanoma cells through mechanisms that are different from ETC complex 1 deficiency.

We next examined all of the components of ETC complexes that were targeted in the CRISPR screen to determine whether a specific complex other than complex I is more essential for melanoma growth in C57BL as compared to NSG mice. *Ndufab1* was unusual relative to most other ETC complex 1 components in being more required for melanoma growth in C57BL as compared to NSG mice (Figure 4d). Components of ETC complexes 2, 3, 4, and 5 were also not more required, on average, for melanoma growth in C57BL as compared to NSG mice (Figure 4d). Therefore, the increased immunogenicity of *Aasdhppt*-deficient and *Ndufab1*-deficient melanomas did not appear to result from a loss of ETC function.

To explore other potential explanations, we re-examined the list of DepMap codependency genes shared by *AASDHPPT* and *NDUFAB1*. Five of these genes were included in the CRISPR screen and 2 of the 5 were more essential for melanoma growth in C57BL as compared to NSG mice (Figure 4d): *LONP1* (Lon peptidase 1, mitochondrial) and *CDIPT* (CDP-diacylglycerol–inositol 3-phosphatidyltransferase). *AASDHPPT*, *NDUFAB1*, *LONP1*, and *CDIPT* shared 16 codependency genes in DepMap that were enriched for gene products that regulate Fe-S cluster assembly (Figure 4e).

To test if *Aasdhppt*-deficient and *Ndufab1*-deficient melanomas exhibit defects in Fe-S cluster proteins, we performed proteomic analysis on *Aasdhppt*-deficient, *Ndufab1*-deficient, and control melanoma cells cultured in atmospheric oxygen versus low oxygen (attained by flushing gas-tight chambers with 1% oxygen). Low oxygen tensions can rescue the levels of Fe-S cluster proteins that are depleted as a result of modest defects in Fe-S cluster assembly (20, 21). We detected between 3660 and 3700 proteins per sample, at least 24 of which are known to bind Fe-S clusters (Extended Data Table 4). Over-representation analysis found that iron binding was among the most significantly enriched differences between mutant and control samples in atmospheric oxygen (Figure 4f) but not in low oxygen (Figure 4g).

Among the proteins detected by proteomic analysis were 16 Fe-S cluster proteins that contained at least one cluster of 4Fe and 4S atoms and 8 that contained only clusters of 2Fe and 2S atoms. Ten Fe-S cluster proteins significantly differed between *Aasdhppt*-deficient and/or *Ndufab1*-deficient as compared to control cells, and all of these contained at least one cluster of 4Fe and 4S atoms. Fe-S-containing proteins that significantly declined in both *Aasdhppt*-deficient and *Ndufab1*-deficient as compared to control cells included Aconitase 1 (Figure 3h), CDK5 regulatory subunit-associated protein 1 (CDKAL1; Figure 3i), and kinesin family member 4 (Kif4; Figure 3j).

We also assessed the levels of selected Fe-S cluster proteins by western blotting. Succinate dehydrogenase B (SDHB; a component of ETC complex 2 which contains Fe-S clusters), but not SDHA (which does not contain Fe-S clusters), levels were lower in *Aasdhppt*-deficient and *Ndufab1*-deficient as compared to control cells when cultured in atmospheric oxygen but not in low oxygen (Figure 4k). While Fe-S cluster protein levels were normalized by culture in low oxygen, the lipoylation defect observed in *Aasdhppt*-deficient and *Ndufab1*-deficient melanoma cells was not rescued by culture in low oxygen (Figure 4k), suggesting that the role of ACP in mitochondrial fatty acid synthesis is independent of Fe-S cluster assembly.

To test if the increased levels of inflammatory factors in *Aasdhppt*-deficient and *Ndufab1*-deficient cells were associated with Fe-S protein depletion, we cultured *Aasdhppt*-deficient, *Ndufab1*-deficient, and control cells in atmospheric oxygen and low oxygen. *Aasdhppt*-deficient and *Ndufab1*-deficient YUMM3.3 cells produced higher levels of PAF (Figure 4l), Eotaxin, GM-CSF, and RANTES (Extended Data Figure 7a) as compared to control cells when cultured in atmospheric oxygen but the levels of these inflammatory cytokines declined when cultured in low oxygen. The levels of inflammatory cytokines produced by control cells also declined in low oxygen as compared to atmospheric oxygen cultures, consistent with culture in atmospheric oxygen depleting Fe-S cluster proteins (20, 21). YUMM1.7 *Aasdhppt*-deficient cells also produced higher levels of Eotaxin, RANTES, and MCP-1 as compared to control cells when cultured in atmospheric oxygen, but the levels of these factors declined when the cells were cultured in low oxygen (Extended Data Figure 7b). Some NKG2D ligands, including Rae-1 and H60, were also expressed at higher levels on the surface of *Aasdhppt*-deficient and *Ndufab1*-deficient as compared to control cells when cultured in atmospheric oxygen but not in low oxygen (Extended Data Figure 7c). Increases in Fe-S cluster proteins in low oxygen were thus associated with decreased production of inflammatory factors/ligands. It was not possible to test if the immunogenicity of these cultured cells changed upon transplantation in vivo because oxygen tensions immediately change upon injection in vivo in a manner that is not experimentally controlled.

To test whether the depletion of Fe-S cluster proteins promotes the expression of inflammatory cytokines, we treated melanoma cells in culture with deferasirox (DFX), an iron chelator that depletes Fe-S cluster proteins (55–57). We observed increased levels of PAF in DFX-treated as compared to control cells (Figure 4m), just as we had observed in *Aasdhppt*-deficient and *Ndufab1*-deficient cells (Figure 3h). Several additional inflammatory cytokines were also present at significantly higher levels in DFX-treated as compared to control cultures, including GM-CSF, RANTES, Monocyte Chemoattractant Protein-1 (MCP-1), Macrophage Inflammatory Protein-1 beta (MIP-1b, CCL4), and Interleukin-5 (IL-5) (Figure 4n), all of which were more highly produced by *Aasdhppt*-deficient and *Ndufab1*-deficient as compared to control cells (Figure 4a-c; Extended Data Figure 5n).

To test if DFX treatment increased immunogenicity, we pretreated wild-type YUMM3.3, YUMM1.7, and YUMM5.2 cells with DFX for 30 minutes and then injected intravenously into NSG and C57BL mice. DFX-treatment did not significantly reduce tumor formation as compared to vehicle-treated cells in NSG mice (Figure 4o, 4q, 4s) but DFX-treated YUMM3.3, YUMM1.7, and YUMM5.2 cells gave rise to 5.4, 3.4, and 23-fold reduced tumor burden as compared to vehicle-treated cells in C57BL mice (Figure 4p, 4r, 4t). Transient DFX treatment thus appeared to increase the immunogenicity of melanoma cells. Iron chelation was previously shown to increase the immunogenicity of ovarian tumors by inducing defects in mitochondrial function that led to cGAS/STING activation (19). While we did not detect increased cGAS/STING signaling in *Aasdhppt*-deficient and *Ndufab1*-deficient as compared to control cells (Extended Data Figure 4j and 4k), defects in iron homeostasis may increase immunogenicity in different cancers through different mechanisms. Fe-S cluster protein depletion may increase the production of inflammatory cytokines as a way of increasing Fe availability for Fe-S cluster assembly, as inflammation increases blood flow and iron levels in tissues (58, 59).

## PPAT depletion is sufficient to increase inflammatory factors and immunogenicity

To test if sustained depletion of Fe-S cluster proteins also increases melanoma cell immunogenicity, we partially depleted Nitrogen fixation S-like 1 (NFS1; the primary sulfur donor for de novo Fe-S cluster synthesis) in YUMM3.3 and YUMM5.2 cells. Since complete deficiency for NFS1 is lethal for cells (20), we reduced NFS1 levels by transfecting melanoma cells with Cas9 and pooled guide RNAs against *Nfs1*, then cultured the cells in low oxygen to mitigate the effect of reduced NFS1 levels on Fe-S cluster proteins. We also cultured the cells continuously in blasticidin to reduce the opportunity for non-transfected cells to outcompete transfected cells over time. This strategy reduced, but did not completely eliminate, *Nfs1* expression as well as the expression of some Fe-S cluster proteins, including Phosphoribosyl pyrophosphate amidotransferase (PPAT) and SDHB (Extended Data Figure 8a). *Nfs1* depletion did not significantly affect the ability of melanoma cells to form tumors after subcutaneous or intravenous injection in NSG mice but it eliminated the ability to form tumors in C57BL mice (Extended Data Figure 8b-g). This further demonstrates that partial depletion of Fe-S cluster proteins can increase the immunogenicity of cancer cells, even when the cells retain proliferative potential.

To better understand the mechanism by which depletion of Fe-S cluster proteins increases the immunogenicity of melanoma cells, we re-examined the data on all 30 Fe-S cluster proteins that were targeted in the CRISPR screen. While many Fe-S proteins tended to be more necessary for melanoma growth in C57BL as compared to NSG mice, SDHB was not more necessary in C57BL as compared to NSG mice (Figure 5a). On the other hand, PPAT showed the largest and most statistically significant differences between C57BL and NSG mice (Figure 5a). PPAT catalyzes the rate-limiting step in de novo purine synthesis, which consumes folate-derived carbon (60). PPAT levels were substantially reduced in *Aasdhppt*-deficient and *Ndufab1*-deficient as compared to control cells cultured in atmospheric oxygen but not in low oxygen (Figure 5b and 5c). *Aasdhppt* and *Ndufab1* were therefore not absolutely necessary to produce PPAT protein but were necessary to sustain PPAT levels when cells were exposed to higher levels of oxygen.

**Figure 5.**
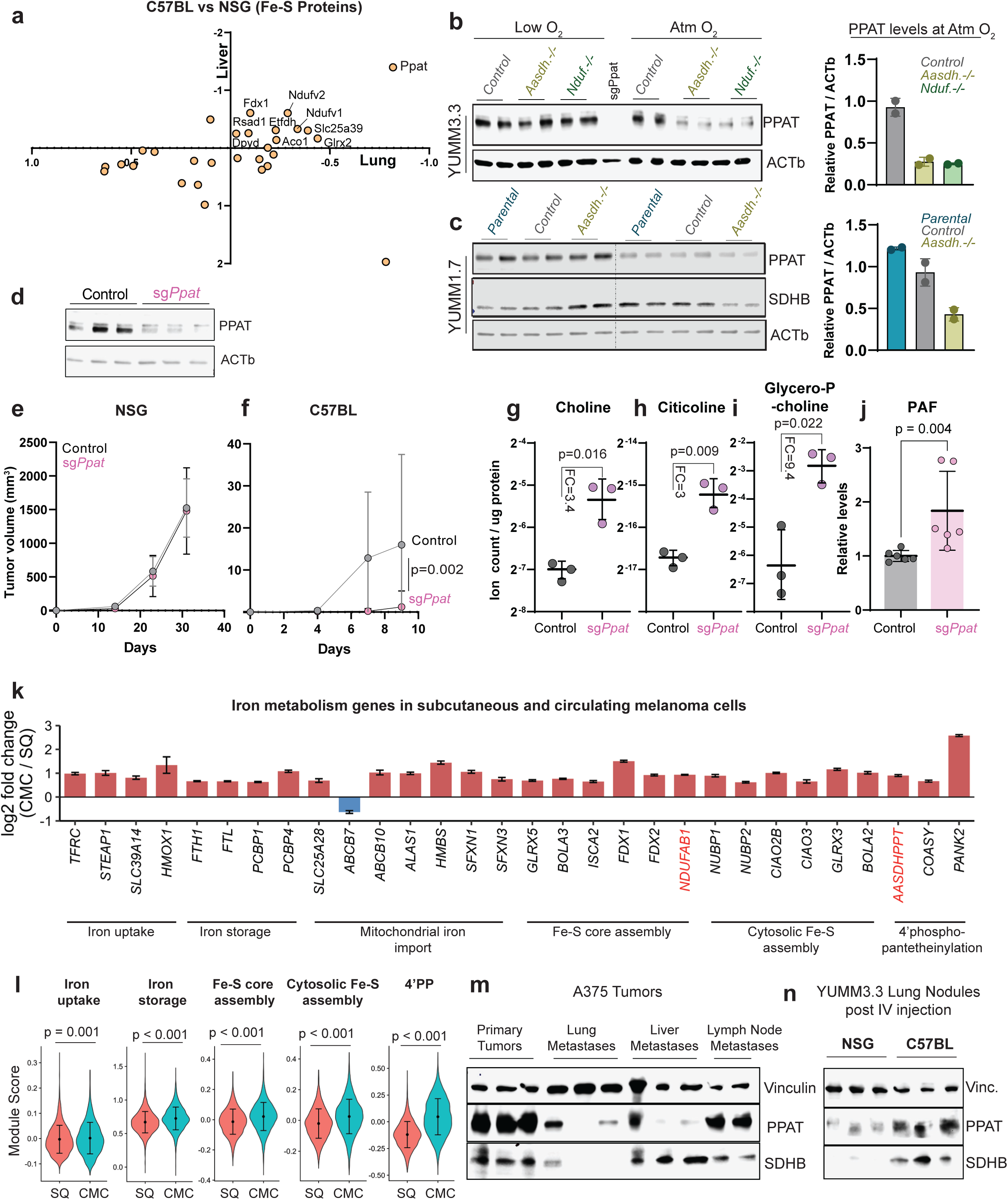
Depletion of the Fe-S protein PPAT increases the production of pro-inflammatory factors. **a,** Primary CRISPR screen (Figure 1b) results for genes that encode 30 Fe-S cluster proteins. For each gene, the log_2_-transformed fold change of sgRNA abundance in the lung or liver relative to input cells, was calculated and then NSG log_2_ fold-change was subtracted from C57BL log_2_ fold-change. Negative values indicate genes were more essential in C57BL as compared to NSG mice. **b, c,** Western blots of PPAT, SDHB, and β-actin (loading control) protein levels in *Aasdhppt*-deficient, *Ndufab1*-deficient, non-targeted control, or parental YUMM3.3 or YUMM1.7 cells cultured in low oxygen or atmospheric oxygen (each panel is representative of 2-3 independent experiments and each lane contains an independently targeted clone). **d,** Western blots of PPAT and β-actin (loading control) protein levels in YUMM3.3 cells transduced with control vector or a pool of sgRNAs targeting *Ppat* (one experiment, each lane contains an independently targeted clone). **e, f,** sg*Ppat* or control YUMM3.3 cells injected subcutaneously into NSG or C57BL mice (one experiment, representative of two independent experiments with 5-10 mice per group). **g-i,** Relative abundance of individual metabolites detected via metabolomic analysis in sg*Ppat* or control YUMM3.3 cells (data are from one experiment with 3 independently-targeted cultures per genotype). **j**, PAF levels by ELISA analysis in sg*Ppat* or control YUMM3.3 cells (data are from 2 independent experiments with a total of 6 independently-targeted cultures per genotype). **k,** Log2 fold-change in the expression of genes that encode iron handling proteins in circulating melanoma cells (CMC) relative to subcutaneous tumor cells (SQ), measured by single-cell RNA sequencing (four samples per cell type, isolated from different mice). Genes are shown if they met the following criteria: a significant difference between CMC and SQ cells (FDR < 0.001), expression in at least 10% of cells, average normalized expression above 0.1 in at least one of the cell populations, and fold change > 1.5 in either direction. Error bars show the standard deviation of the log2 fold change across 500 randomly selected CMC and SQ cells (see Extended Data Table 6 for additional data on these genes). **l,** Gene set module scores for iron uptake, iron storage, Fe-S core assembly, cytosolic Fe-S assembly, and 4’phosphopantetheinylation pathways. **m,** Western blots showing the levels of Vinculin, PPAT and SDHB protein in primary tumors, or metastatic nodules from lung, liver or lymph nodes of NSG mice subcutaneously injected with A375 melanoma cells (data are representative of 2 independent experiments; each lane per tumor site is collected from different mouse). **n,** Western blot showing the levels of Vinculin, PPAT and SDHB protein in lung metastatic nodules from NSG or C57BL mice intravenously injected with YUMM3.3 melanoma cells (one experiment, each lane is from a different mouse). Each dot represents a different mouse (b, c, and g-j). Data represent mean ± standard deviation. Statistical significance was assessed using nparLD tests followed by Benjamini-Hochberg multiple comparisons adjustments (**e** and **f**), Student’s *t*-tests followed by Holm-Sidak’s multiple comparisons adjustments (**g–i**), a Mann-Whitney test (j), or Mann-Whitney tests followed by Benjamini-Hochberg’s multiple comparisons adjustment (l). All statistical tests were two-sided.

To test if *Ppat* depletion was sufficient to increase the production of inflammatory factors by melanoma cells, we used CRISPR to partially delete *Ppat* from YUMM3.3 cells. We reduced PPAT levels by transfecting melanoma cells with Cas9 and pooled guide RNAs against *Ppat*, then cultured the cells in hypoxanthine, a substrate for the purine salvage pathway, which mitigates the effect of PPAT deficiency (60). This strategy reduced but did not completely eliminate PPAT (Figure 5d). Even incomplete *Ppat* deletion prevented the formation of subcutaneous tumors in C57BL (Figure 5f, Extended Data Figure i), but not NSG (Figure 5e, Extended Data Figure h) mice. PPAT-depleted melanoma cells also had significantly increased levels of choline (Figure 5g), citicoline (Figure 5h), glycerophosphocholine (5i), and PAF (Figure 5j) as compared to control cells, just as observed in *Aasdhppt*-deficient and *Ndufab1*-deficient cells (Figure 3d-h). Similarly, PPAT-depleted melanoma cells generally had increased levels of Eotaxin, GM-CSF, RANTES, MCP-1, and IL-6 as compared to control cells (Extended Data Figure 8j). Reduced PPAT function thus increases the expression of inflammatory factors and the immunogenicity of melanoma cells.

Since elevated oxygen levels deplete Fe-S cluster proteins (20, 21) we hypothesized that Fe-S clusters become limiting in vivo as melanoma cells metastasize through the blood (2–5). To test this, we transplanted patient-derived melanoma cells into NSG mice and performed single-cell RNA sequencing on melanoma cells sorted from subcutaneous tumors (SQ) and circulating melanoma cells (CMCs) from the blood. Genes that encode proteins that regulate iron uptake, iron storage, Fe-S core assembly in mitochondria, cytosolic Fe-S cluster assembly, and 4’phosphopantetheinylation (Extended Data Table 6) were frequently more highly expressed in circulating as compared to subcutaneous melanoma cells (Figure 5k and 5l). These included *Aasdhppt* and *Ndufab1,* which were both significantly more highly expressed in circulating as compared to subcutaneous melanoma cells (see red highlighted genes in Figure 5k), suggesting that circulating melanoma cells may be more dependent upon these gene products as compared to cells in primary tumors, consistent with the result of our CRISPR screen.

To assess these changes during metastasis at the protein level, we subcutaneously transplanted A375 human melanoma cells into NSG mice and collected lung, liver, and lymph node metastases. SDHB and PPAT protein levels were lower in lung metastases as compared to subcutaneous tumors (Figure 5m), consistent with oxygen depleting Fe-S cluster proteins in the lung (20, 21). PPAT, but not SDHB, levels were lower in liver metastases as compared to primary tumors (Figure 5m). Neither PPAT nor SDHB levels differed between primary tumors and lymph node metastases (lymph nodes are hypoxic (61); Figure 5m). PPAT and SDHB levels were also consistently lower in lung metastases as compared to subcutaneous tumors formed by mouse YUMM3.3, YUMM1.7, and YUMM5.2 melanomas in C57BL mice (Extended Data Figure 8k). However, when we compared PPAT and SDHB levels between established lung metastases (>5mm in diameter) in C57BL versus NSG mice, the levels of both Fe-S cluster proteins were higher in the C57BL tumors, suggesting that tumors in immunocompetent mice selected for elevated PPAT and SDHB as compared to immunocompromised mice (Figure 5n). Overall, the data suggest that Fe-S cluster proteins are depleted during metastasis, increasing immunogenicity and reducing the ability to form tumors in immunocompetent environments (Extended Data Figure 8l). This renders metastasizing cells particularly dependent upon gene products such as AASDHPPT, ACP, and PPAT which promote the assembly of Fe-S cluster proteins and reduce immunogenicity.

To test whether Fe-S cluster synthesis negatively correlates with the infiltration of NK cells into human melanomas, we analyzed RNA sequencing data from 443 melanoma biopsies (Skin Cutaneous Melanoma) in The Cancer Genome Atlas (TCGA-SKCM) (Extended Data Table 7). We used a published gene set that reflects NK cell infiltration into human melanomas (62) to test whether *AASDHPPT*, *NDUFAB1*, or *NFS1* expression negatively correlated with NK cell infiltration into these tumors. Consistent with the data in mouse models, *AASDHPPT*, *NDUFAB1*, and *NFS1* expression each significantly and negatively correlated with NK infiltration score in TCGA-SKCM specimens (Extended Data Figure 9a-c). We observed similar results in an independent cohort of 108 melanoma biopsies from a different database (63) (Extended Data Figure 9d-f). Gene sets involved in Fe-S cluster assembly (Extended Data Figure 9g,h) and 4′-phosphopantetheinylation (Extended Data Figure 9i-j) also negatively correlated with NK infiltration in both cohorts. These data suggest that Fe-S cluster proteins regulate melanoma immunogenicity in both mice and humans.

## Discussion

CRISPR screening identified mutations in *Aasdhppt* and *Ndufab1* that depleted certain Fe-S cluster proteins, including PPAT (Figure 5b, 5c), revealing increased dependence of metastasizing cells upon Fe-S cluster assembly to suppress immunogenicity. Deficiency for *Aasdhppt*, *Ndufab1, or Ppat* increased the production of several inflammatory factors (Figure 4a-c, Extended Data Figure 8f), including PAF (Figure 5j). Elevated PAF levels in *Aasdhppt*- and *Ndufab1*-deficient cells increased NK cell infiltration and prevented tumor formation in immunocompetent mice (Figure 3i-r). To our knowledge, PAF has not previously been shown to increase immunogenicity or to suppress tumorigenesis by cancer cells. Deficiency for *Aasdhppt* or *Ndufab1* did not prevent tumor formation in immunocompromised NSG mice, though these tumors grew more slowly than control tumors (Figure 2b, 2d, 2f, 2h). The slower growth of tumors in NSG mice may reflect reduced mitochondrial function or increased anti-cancer activity by innate immune cells in the absence of *Aasdhppt* or *Ndufab1*.

Fe-S cluster assembly is regulated by both oxygen and iron levels in a manner that could lead to context-dependent fluctuations in the abundance of Fe-S cluster proteins in cancer cells. Since higher oxygen levels deplete Fe-S cluster proteins (20, 21), the entry of melanoma cells into the blood would be expected to deplete Fe-S cluster proteins. This could potentially explain why cancer cells become more dependent upon mitochondrial function during metastasis (9–13): increased mitochondrial function could increase the generation of Fe-S clusters and the production of Fe-S cluster proteins (64). Our data further suggest that metastasizing cells in the blood increase the expression of iron transporters (Figure 6k, 6l) as a way of increasing the intracellular availability of iron for synthesis of Fe-S clusters (65).

Cells within established tumors that experience Fe-S cluster protein depletion, such as from iron depletion in poorly perfused regions of the tumor, could potentially benefit from secreting inflammatory factors. This could increase blood flow to the affected tissue/tumor (58), increasing tissue iron levels (59), and iron available for Fe-S cluster assembly (59, 66), though this would be at the cost of recruiting immune cells. The observation that Fe-S cluster protein depletion increases the immunogenicity of cancer cells could have important implications for cancer progression.

## ACKNOWLEDGEMENTS

S.J.M. is a Howard Hughes Medical Institute (HHMI) Investigator, the Mary McDermott Cook Chair in Pediatric Genetics, the Kathryn and Gene Bishop Distinguished Chair in Pediatric Research, the director of the Hamon Laboratory for Stem Cells and Cancer, and a Cancer Prevention and Research Institute of Texas Scholar. H.F.A is a Cancer Research Institute Postdoctoral Fellow. This research was supported by the Cancer Prevention and Research Institute of Texas (RP170114 and RP180778) and the National Institutes of Health (U01 CA228608 and U54 CA268072). We thank Morrison lab members Benjamin Knight, Devon Moose, and Nisi Jiang for helping with data analysis and flow cytometry, the BioHPC (High Performance Computing) core for computational resources and data storage; Yoon Jung Kim and the CRI Sequencing Core Facility, M. Ortiz, F. Lins, and the Moody Foundation Flow Cytometry Facility; T. Matthews, L. Zacharias, and the CRI Metabolomics Core Facility; and A. Lemoff and UTSW Proteomics Core. This article is subject to HHMI’s Open Access to Publications policy. The Children’s Research Institute Metabolomics Facility is supported by the Cancer Prevention Research Institute of Texas (CPRIT Core Facilities Support Award RP240494). HHMI lab heads have previously granted a nonexclusive CC BY 4.0 license to the public and a sublicensable license to HHMI in their research articles. Pursuant to those licenses, the author-accepted manuscript can be made freely available under a CC BY 4.0 license immediately upon publication.

## AUTHOR CONTRIBUTIONS

H.F.A and S.J.M. conceived the project, designed and interpreted experiments, and wrote the manuscript. H.F.A performed most experiments, with technical assistance from R.Z., G.G., D.C., X.W., M.H.M., A.F.C. and A.T. in some experiments. T.W. performed single cell RNA sequencing. Z.Z. performed statistical analyses and analyzed patient data.

## AUTHOR INFORMATION

Correspondence and requests for materials should be addressed to S.J.M.

## EXTENDED DATA

**Extended Data Figure 1.**
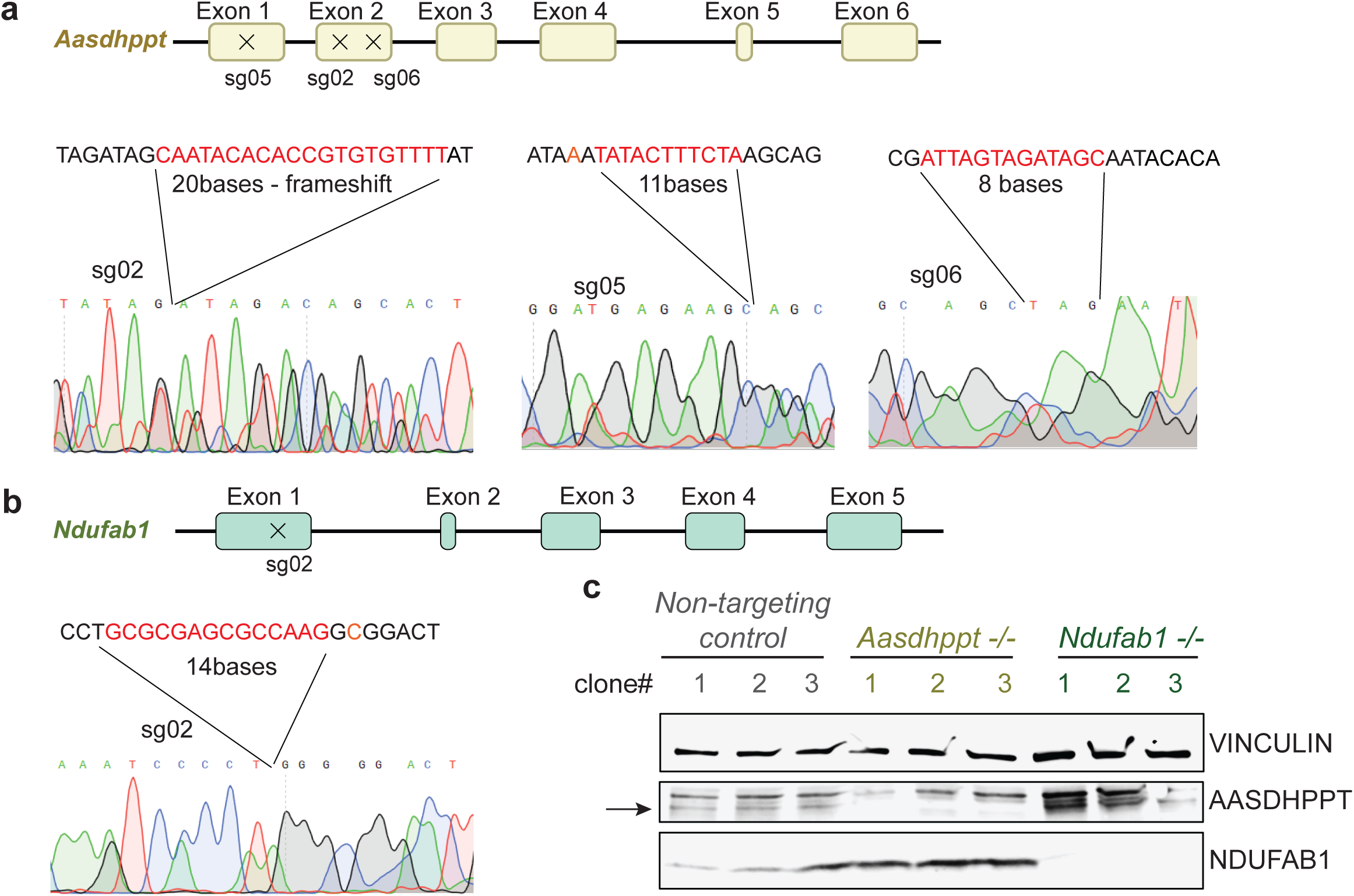
Generation of *Aasdhppt*-deficient and *Ndufab1*-deficient melanomas. **a-b,** Targeting strategies to generate frameshift deletions in exon 1 or 2 of *Aasdhppt* (**a**) or in exon 1 of *Ndufab1* (**b**) in YUMM3.3 cells. **c,** Western blots showing 3 independently-targeted *Aasdhppt*-deficient clones, 3 independently-targeted *Ndufab1*-deficient clones, and AASDHPPT and NDUFAB1 expression in non-targeted control clones (transfected with negative control sgRNAs that did not target coding sequences (13) and transiently transfected with Cas9). Each lane represents an independently targeted clone.

**Extended Data Figure 2.**
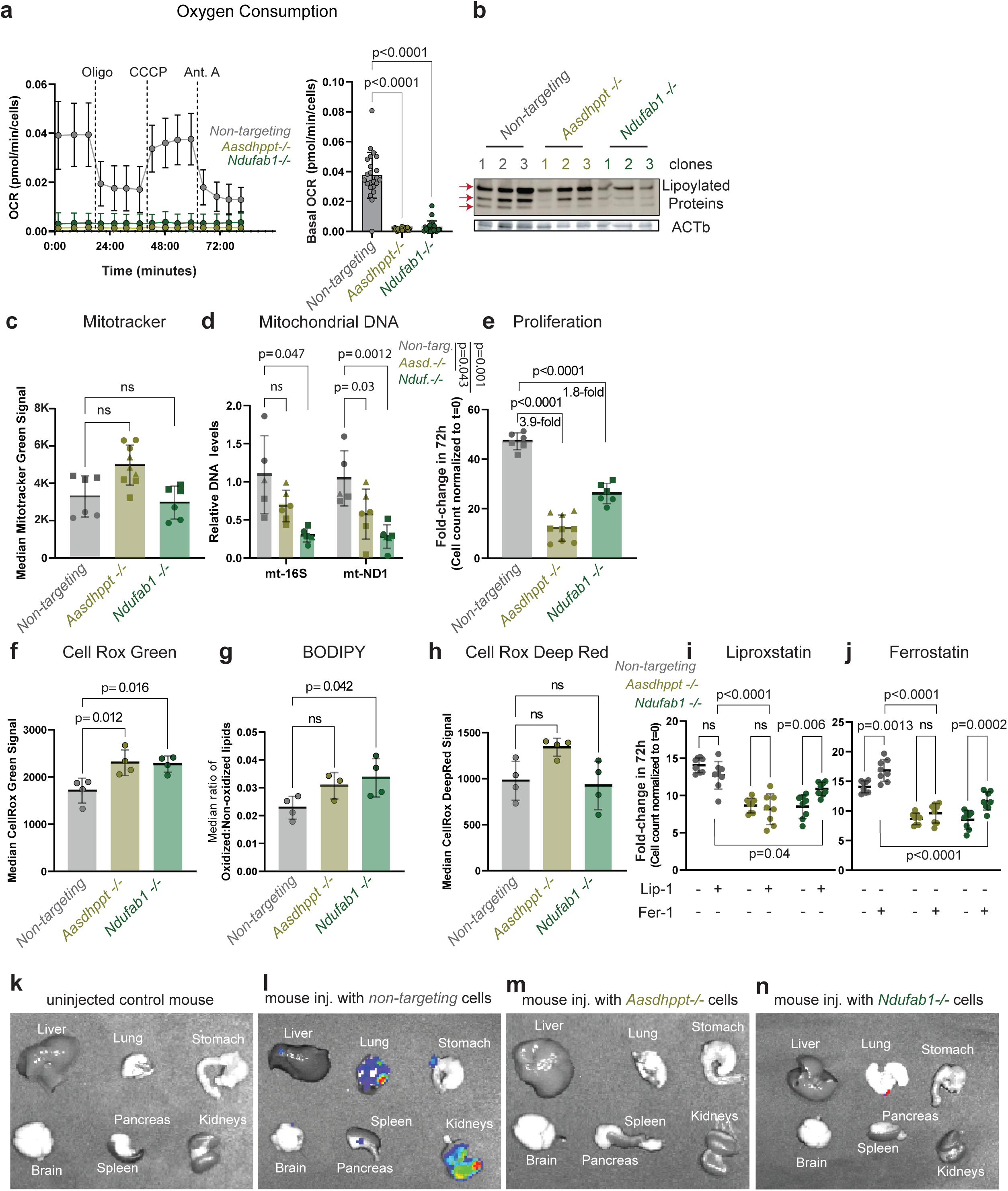
*Aasdhppt*-deficient and *Ndufab1*-deficient melanoma cells exhibit impaired mitochondrial function. **a,** Oxygen consumption rates (OCR) by Seahorse analysis for *Aasdhppt*-deficient, *Ndufab1*-deficient, and control YUMM3.3 cells (one experiment is shown with one clone and 23 cultures per genotype; the results are representative of 2 independent experiments with a total of 2 clones per genotype). The basal OCR (right) was determined by averaging OCR values before oligomycin (oligo) treatment. **b,** Western blot of lipoylated proteins in *Aasdhppt*-deficient, *Ndufab1*-deficient, and control YUMM3.3 cells. Each lane represents cells from an independently targeted clone (representative of two independent experiments). **c,** Cultured *Aasdhppt*-deficient, *Ndufab1*-deficient, and control YUMM3.3 cells were stained with Mitotracker Green (which reflects mitochondrial mass) and analyzed by flow cytometry (data reflect one experiment with 2-3 independently targeted clones (different shapes reflect different clones) and 6 to 9 cultures per genotype; results are representative of two independent experiments). **d,** Mitochondrial DNA content was determined by quantitative PCR using primers that amplify two mitochondrial DNA loci (*mt-16S* and *mt-ND1*) and one nuclear DNA locus (*Hk1*) in *Aasdhppt*-deficient, *Ndufab1*-deficient, and control YUMM3.3 cells. The data reflect the ratio of mitochondrial to nuclear DNA, normalized to control cells (data represent one experiment with 3 independently targeted lines and 5 to 6 cultures per genotype; results are representative of two independent experiments). **e, i, j,** Fold-change in the number of *Aasdhppt*-deficient, *Ndufab1*-deficient, or control YUMM3.3 cells over 72 hours in standard cultures (**e**) or cultures supplemented with liproxstain (**i**) or ferrostatin (**j**) (each panel reflects data from one representative experiment with 1-3 independently targeted lines and 6 to 9 cultures per genotype; results are representative of two or three independent experiments per panel). **f-h,** Flow cytometric analysis of CellRox Green (**f,** which detects nuclear and mitochondrial ROS according to the manufacturer), BODIPY C11 (**g**, which detects lipid ROS (42)), and CellRox DeepRed (**h**, which detects cytoplasmic ROS according to the manufacturer) staining in cultured *Aasdhppt*-deficient, *Ndufab1*-deficient, and non-targeted control YUMM3.3 cells (data are from one experiment with 3-4 cultures per genotype; data are representative of two independent experiments). **k-n,** Representative bioluminescence imaging of visceral organs from a negative control C57BL mouse not injected with melanoma cells (**k**), a positive control C57BL mouse injected intravenously with non-targeted control cells (**l**), or C57BL mice injected with *Aasdhppt*-deficient (**m**), or *Ndufab1*-deficient (**n**) YUMM3.3 cells (the data are from one experiment to illustrate the output of bioluminescence analysis). The presence of melanoma cells in visceral organs is indicated by blue/green/red bioluminescence, which was quantitated as total photon flux (photons/s). Organs from a control mouse not injected with melanoma cells were analyzed to determine background bioluminescence, which was subtracted from the signals obtained from mice injected with melanoma cells. Each dot represents a different culture (a and c-j). All data represent mean ± standard deviation. Statistical significance was assessed using Kruskal-Wallis tests with Dunn’s multiple comparisons adjustments (**a** and **c**), one-way ANOVA followed by Dunnett’s multiple comparisons adjustments (**d–h**) or a Welch’s one-way ANOVA followed by Dunnett’s T3 multiple comparisons adjustment (**d**), or two-way ANOVAs followed by Dunnett’s multiple comparison adjustments (**i** and **j**). All statistical tests were two-sided.

**Extended Data Figure 3.**
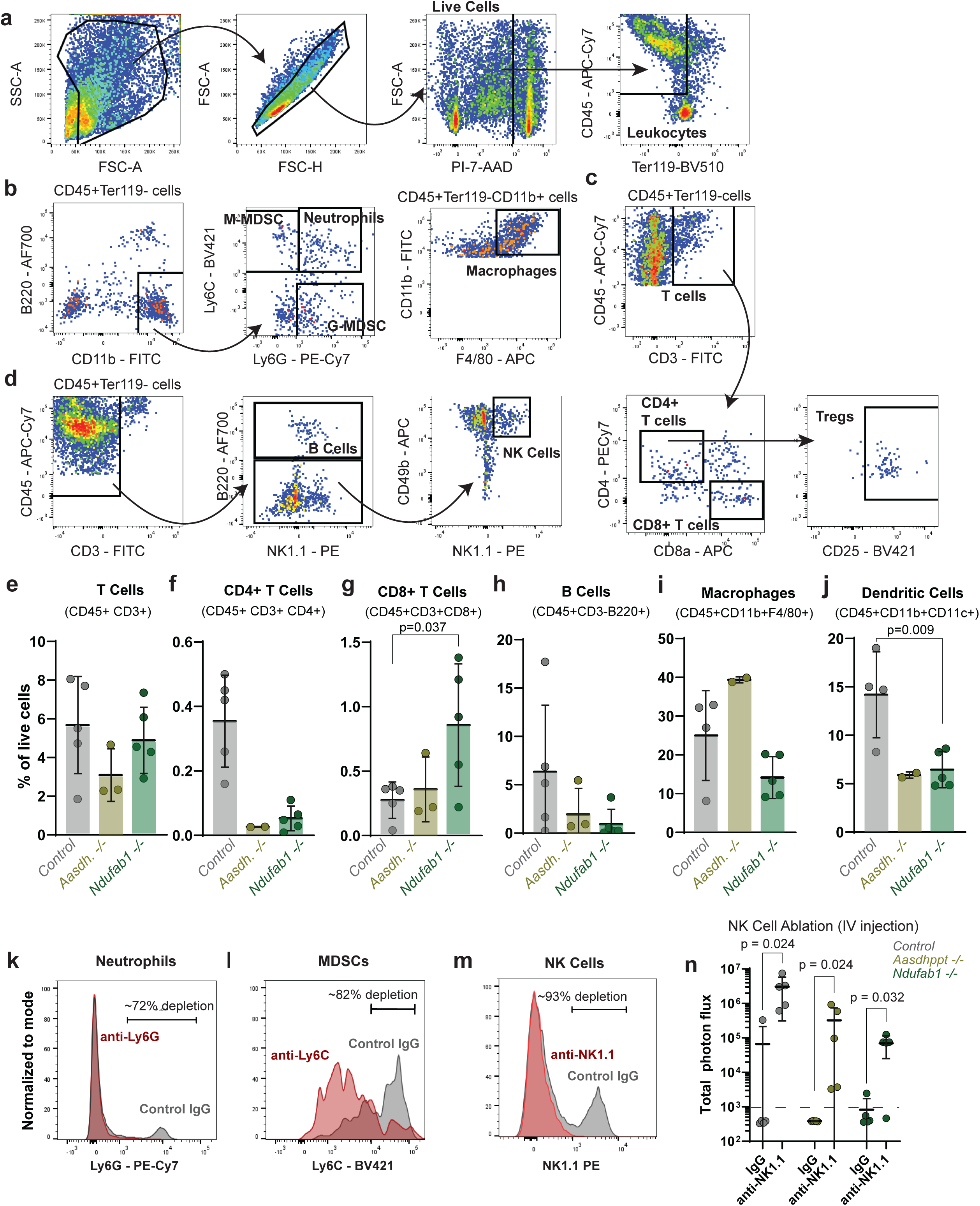
Profiling of immune cells that infiltrated into *Aasdhppt*-deficient and *Ndufab1*-deficient tumors. **a-d**, Flow cytometry plots showing the markers and gating strategies used to identify mouse leukocytes (**a**); myeloid cells, myeloid-derived suppressor cells (MDSCs), neutrophils, and macrophages (**b**); CD4^+^, CD8^+^, or regulatory T cells (**c**); B cells, or natural killer (NK) cells (**d**). **e-j**, The frequencies of CD3^+^ T cells (**e**), CD3^+^CD4^+^ T cells (**f**), CD3^+^CD8^+^ T cells (**g**), B cells (**h**), macrophages (**i**), and dendritic cells (**j**; all as a percentage of live tumor cells) in subcutaneous tumors formed by *Aasdhppt*-deficient, *Ndufab1*-deficient, or non-targeted control YUMM3.3 cells in C57BL mice (2 independent experiments with a total of 2 to 5 mice per genotype). **k-m,** Depletion of Neutrophils (**k**), MDSCs (**l**), or NK cells (**m**) in spleen (**k**) or subcutaneous tumors (**l, m**) of mice treated with anti-Ly6G (**k**), anti-Ly6C (**l**) or anti-NK1.1 (**m**) antibodies (each panel contains data from one experiment showing results that were representative of analyses performed on two mice treated with depleting antibodies and two mice treated with isotype-control IgG). **n**, We depleted NK cells in C57BL mice by treating with anti-NK1.1 antibodies, then intravenously injected *Aasdhppt*-deficient, *Ndufab1*-deficient, or non-targeted control YUMM3.3 cells into these mice and measured overall cancer burden 17 days later by performing bioluminescence analysis on visceral organs (data are from 5 mice per treatment per genotype in one experiment). Each dot represents a different mouse (e-j and n). Data represent mean ± standard deviation (e-j and n). Statistical significance was assessed using one-way ANOVAs followed by Dunnett’s multiple comparisons adjustments (**e**-**j**) or Mann-Whitney tests followed by Holm-Sidak’s multiple comparisons adjustments (**n**). All statistical tests were two-sided.

**Extended Data Figure 4.**
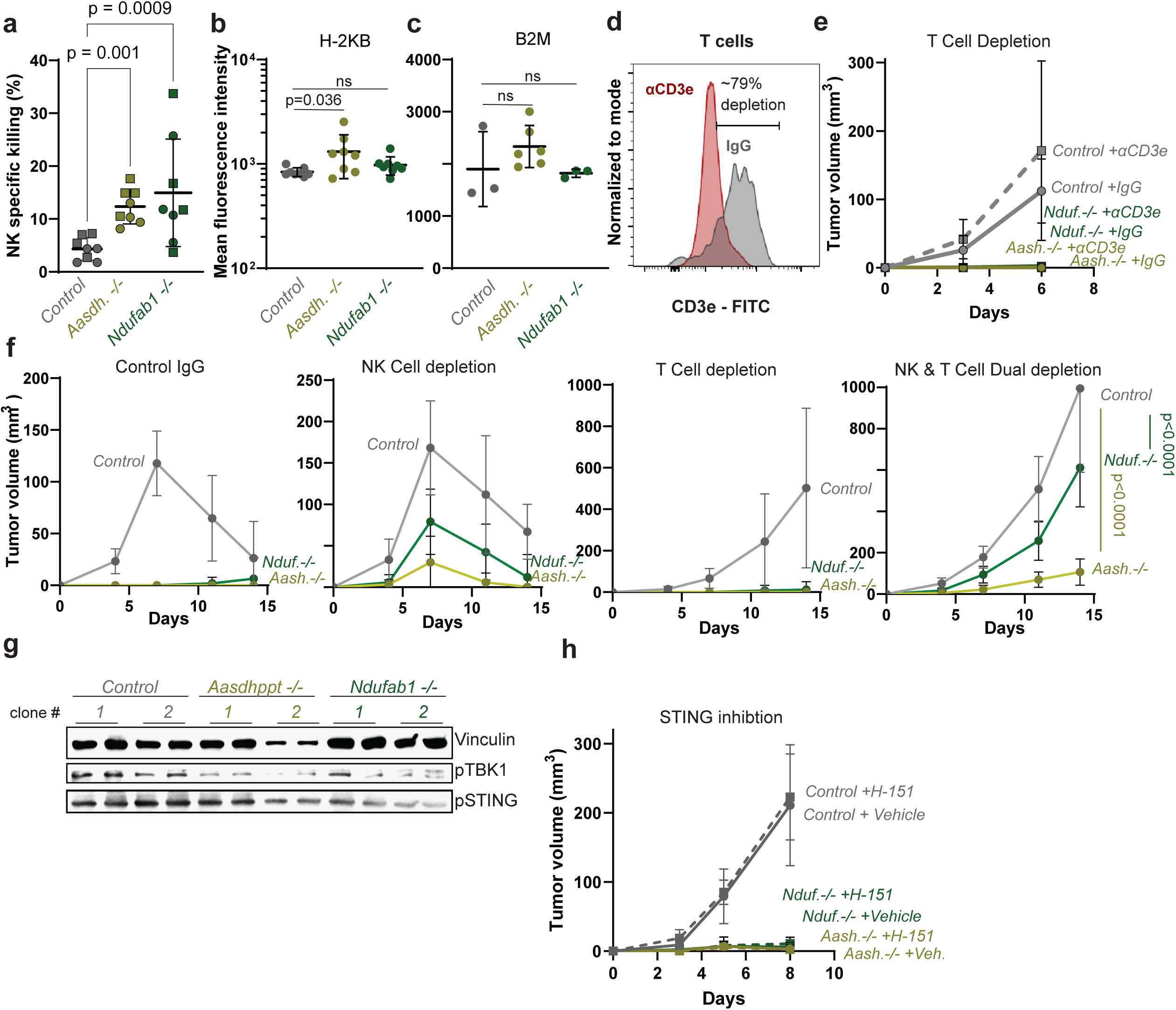
T cell ablation or STING antagonist does not rescue tumor formation by *Aasdhppt*-deficient or *Ndufab1*-deficient melanomas in C57BL mice. **a,** *Aasdhppt*-deficient, *Ndufab1*-deficient or control cells were cultured by themselves or with splenic NK cells for 6 hours. Dead and live cells were distinguished by propidium iodide staining and quantitated by flow cytometry. NK-specific killing was calculated by subtracting the percentage of dead cells in monocultures from matched co-cultures of melanoma cells with NK cells and dividing by the percentage of live cells in the monocultures to normalize for differences among melanomas in viability in culture (a total of 8 cultures per condition per genotype from two independent experiments). **b, c,** Flow cytometric analysis of H-2KB (**b**) and β2 microglobulin (B2M; **c**) on the surface of *Aasdhppt*-deficient, *Ndufab1*-deficient, or non-targeted control YUMM3.3 cells (data are from 2 independent experiments with a total of 3-8 cultures per genotype). **d-e,** We depleted T cells in C57BL mice by treating with anti-CD3ε antibodies (**d**), then subcutaneously injected *Aasdhppt*-deficient, *Ndufab1*-deficient, or non-targeted control YUMM3.3 cells into anti-CD3ε or isotype control antibody treated mice and monitored subcutaneous tumor growth over time (**e**; one experiment with 9 mice per treatment per genotype). **f,** Subcutaneous tumor growth from *Aasdhppt*-deficient, *Ndufab1*-deficient or control YUMM3.3 melanoma cells in C57BL mice treated with isotype control, anti-NK1.1, and/or anti-CD3ε antibodies (one experiment with 10 mice per treatment per genotype). **g,** Western blot showing the levels of Vinculin, phospho-STING (pSTING, and phospho-TBK1 (pTBK1) in *Aasdhppt*-deficient, *Ndufab1*-deficient, and non-targeted control YUMM3.3 cells (representative of two independent experiments). **h**, *Aasdhppt*-deficient, *Ndufab1*-deficient, and control YUMM3.3 mouse melanoma cells were injected subcutaneously into C57BL mice that received daily intraperitoneal injections of vehicle (DMSO) or H-151 STING antagonist (one experiment with 10 mice per treatment). Each dot represents a different culture (a-c). Data represent mean ± standard deviation. Statistical significance was assessed using one-way ANOVAs followed by Dunnett’s multiple comparisons adjustments (**a** and **c**), a Kruskal-Wallis test followed by Dunn’s multiple comparisons adjustment (**b**), or nparLD tests followed by Benjamini-Hochberg’s multiple comparisons adjustments (**e, f,** and **h**). All statistical tests were two-sided.

**Extended Data Figure 5.**
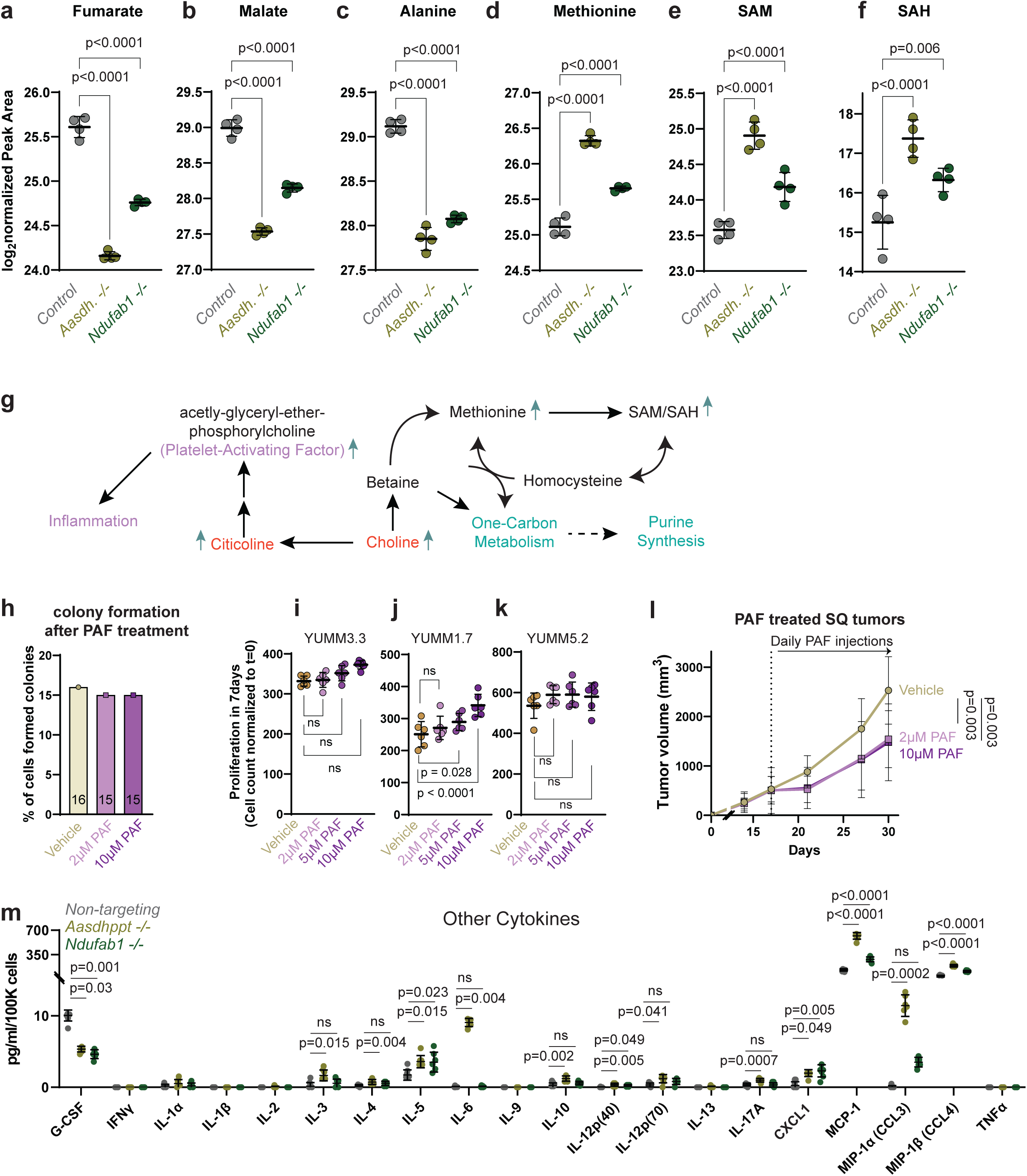
Levels of metabolites and inflammatory cytokines produced by *Aasdhppt*-deficient or *Ndufab1*-deficient as compared to control cells. **a-f,** Relative abundance of metabolites in *Aasdhppt*-deficient, *Ndufab1*-deficient, or non-targeted control YUMM3.3 cells (data are from one experiment with 4 cultures per genotype, representative of 3 independent experiments). **g,** Schematic showing the relationship between choline metabolism, PAF, and one-carbon metabolism. Blue arrows indicate metabolites that accumulate in both *Aasdhppt*-deficient and *Ndufab1*-deficient as compared to control cells. **h,** Parental YUMM3.3 cells were cultured in the presence of PBS (Vehicle), 2 µM PAF, or 10 µM PAF for 48 hours, then replated at 1 cell /well to determine the percentage of cells that formed colonies (one experiment with 96 wells per genotype). **i-k,** Parental YUMM3.3 (**i**), YUMM1.7 (**j**), and YUMM5.2 (**k**) cells were cultured in PBS (Vehicle), 2 µM, 5µM or 10µM PAF and the fold-change in cells was determined over a week of culture (data are from two experiments per YUMM line with 6 cultures per treatment per experiment). **l,** Parental YUMM3.3 cells were injected subcutaneously into C57BL mice, allowed to grow to approximately 1 cm in diameter, then the tumors were injected with vehicle (PBS), 2µM PAF, or 10µM PAF daily (data are from one experiment with 9-10 mice per treatment). **m,** Levels of inflammatory cytokines by ELISA analysis in the medium in which *Aasdhppt*-deficient, *Ndufab1*-deficient, or non-targeted control YUMM3.3 cells were cultured (data are from one experiment with 6 cultures per genotype and are representative of 3 independent experiments). Each dot represents a different mouse (a-f and l) or culture (i-k and m). Data represent mean ± standard deviation. Statistical significance was assessed using generalized linear modeling followed by Wald tests and Benjamini-Hochberg’s multiple comparisons adjustments (**a–f**), a two-way ANOVA followed by Dunnett’s multiple comparisons adjustments (**i-k**), nparLD tests followed by Benjamini-Hochberg’s multiple comparisons adjustments (**l**), or one-way ANOVAs followed by Dunnett’s, Kruskal-Wallis tests followed by Dunn’s, or Mann-Whitney tests followed by Holm-Sidak’s multiple comparisons adjustments (**m**). All statistical tests were two-sided.

**Extended Data Figure 6.**
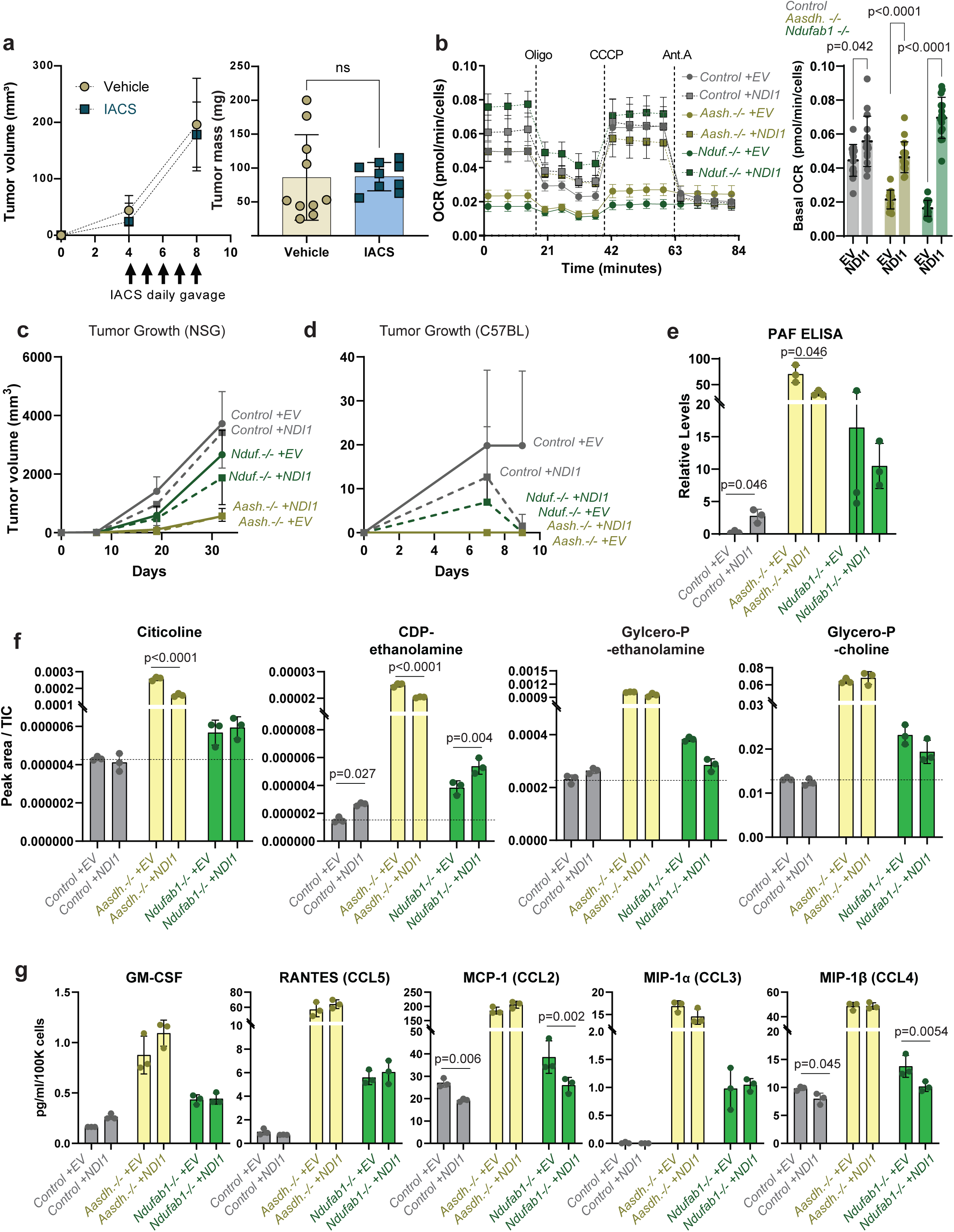
Restoring mitochondrial electron transport chain complex I (ETC1) function does not rescue the immunogenicity of *Aasdhppt*-deficient or *Ndufab1*-deficient melanoma cells. **a,** Mice with subcutaneous tumors formed by parental YUMM3.3 cells were treated with IACS-010759 (which inhibits ETC1) or DMSO (vehicle control) beginning when the tumors became palpable. Tumor volume (left) was measured before and after the treatments and tumor mass was measured at endpoint (right; one experiment with 9-10 mice per treatment). **b,** The oxygen consumption rates (OCR) of *Aasdhppt*-deficient, *Ndufab1*-deficient, or non-targeted control YUMM3.3 cells, transfected with *NDI1* (yeast ETC1 (47)) or empty vector control, were measured using a Seahorse Analyzer. Basal OCR (right) was determined by averaging OCR values before Oligomycin (Oligo) treatment (data are from one experiment with 15-16 cultures per treatment per genotype). **c-d,** *Aasdhppt*-deficient, *Ndufab1*-deficient, or non-targeted control YUMM3.3 cells, transfected with *NDI1* or empty vector control, were injected subcutaneously into NSG (**c**) or C57BL (**d**) mice then tumor growth was monitored over time (data are from one experiment with 4 to 9 mice per group). **e,** The levels of PAF were assessed by ELISA analysis in the culture medium from Aasdhppt-*deficient*, Ndufab1-*deficient*, and control YUMM3.3 cells transfected with empty vector or *NDI1* (one experiment with three cultures per group). **f,** Relative abundance of metabolites in *Aasdhppt*-deficient, *Ndufab1*-deficient, or non-targeted control YUMM3.3 cells transfected with empty vector or *NDI1* (one experiment with 3 cultures per genotype). **g,** Levels of inflammatory cytokines assessed by ELISA analysis in the medium in which *Aasdhppt*-deficient, *Ndufab1*-deficient, or non-targeted control cells, transfected with *NDI1* or empty vector control, were cultured (one experiment with 3 cultures per treatment per genotype). Each dot represents a different mouse (a, c, and d) or culture (b, e, f, and g). Data represent mean ± standard deviation. Statistical significance was assessed using an nparLD test (**a**, left), nparLD tests followed by Benjamini-Hochberg’s multiple comparisons adjustments (**c**, and **d**), a Mann-Whitney test (**a**, right), a two-way ANOVA followed by Sidak’s multiple comparisons adjustments (**b**), Student’s t test followed by Holm–Sidak’s multiple comparisons adjustment (**e**), two-way ANOVAs followed by Sidak’s multiple comparisons adjustments (**f** and **g**), one-way ANOVAs followed by Sidak’s multiple comparisons adjustments (**g**), or Mann-Whitney tests followed by Holm-Sidak’s multiple comparisons adjustments (g). All statistical tests were two-sided.

**Extended Data Figure 7.**
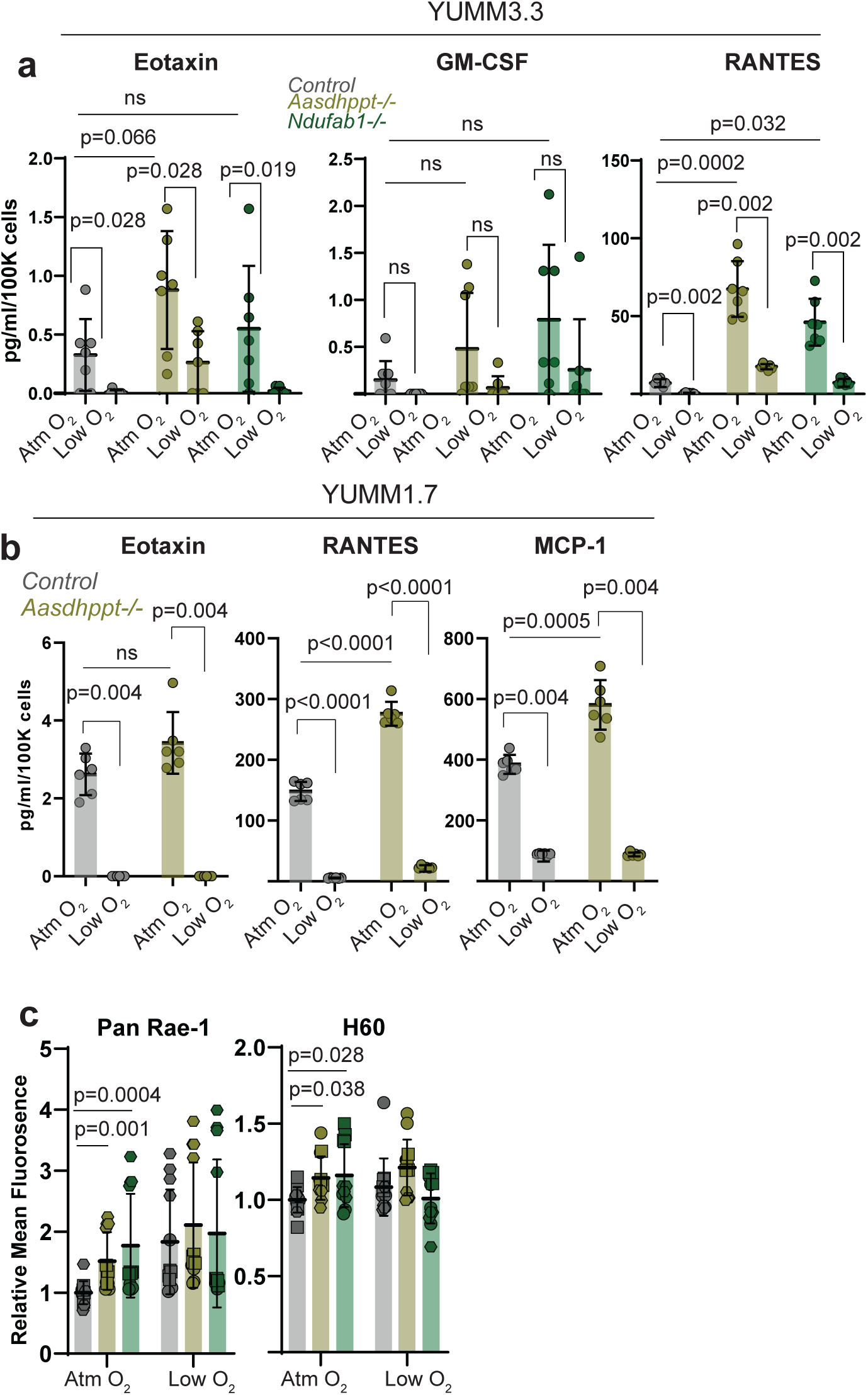
Effect of culture in low versus atmospheric oxygen on the levels of Fe-S cluster proteins and inflammatory cytokines produced by *Aasdhppt*-deficient and *Ndufab1*-deficient cells. **a-b,** The levels of inflammatory cytokines were assessed by ELISA analysis in the culture medium from *Aasdhppt*-deficient, *Ndufab1*-deficient, and control YUMM3.3 (**a**) or YUMM1.7 (**b**) cells cultured in atmospheric oxygen or low oxygen (data are from one (**b**) or two (**a**) independent experiments with a total of three independently targeted clones and 6-7 cultures per genotype). **c,** NKG2D ligand levels by flow cytometry in *Aasdhppt*-deficient, *Ndufab1*-deficient, and non-targeted control YUMM3.3 cells (3 independent experiments with a total of 12 cultures per genotype per culture condition). Each dot represents a different culture. Data represent mean ± standard deviation. Statistical significance was assessed using Student’s *t*-tests (**a** and **b**) or Mann-Whitney tests (**a** and **b**) followed by Holm-Sidak’s multiple comparisons adjustments, one-way ANOVAs followed by Dunnett’s multiple comparisons adjustments (**b** and **c**), Kruskal Wallis tests followed by Dunn’s multiple comparisons adjustments (**a** and **c**), or a two-way ANOVA followed by Sidak’s multiple comparisons adjustments (**b**). All statistical tests were two-sided.

**Extended Data Figure 8.**
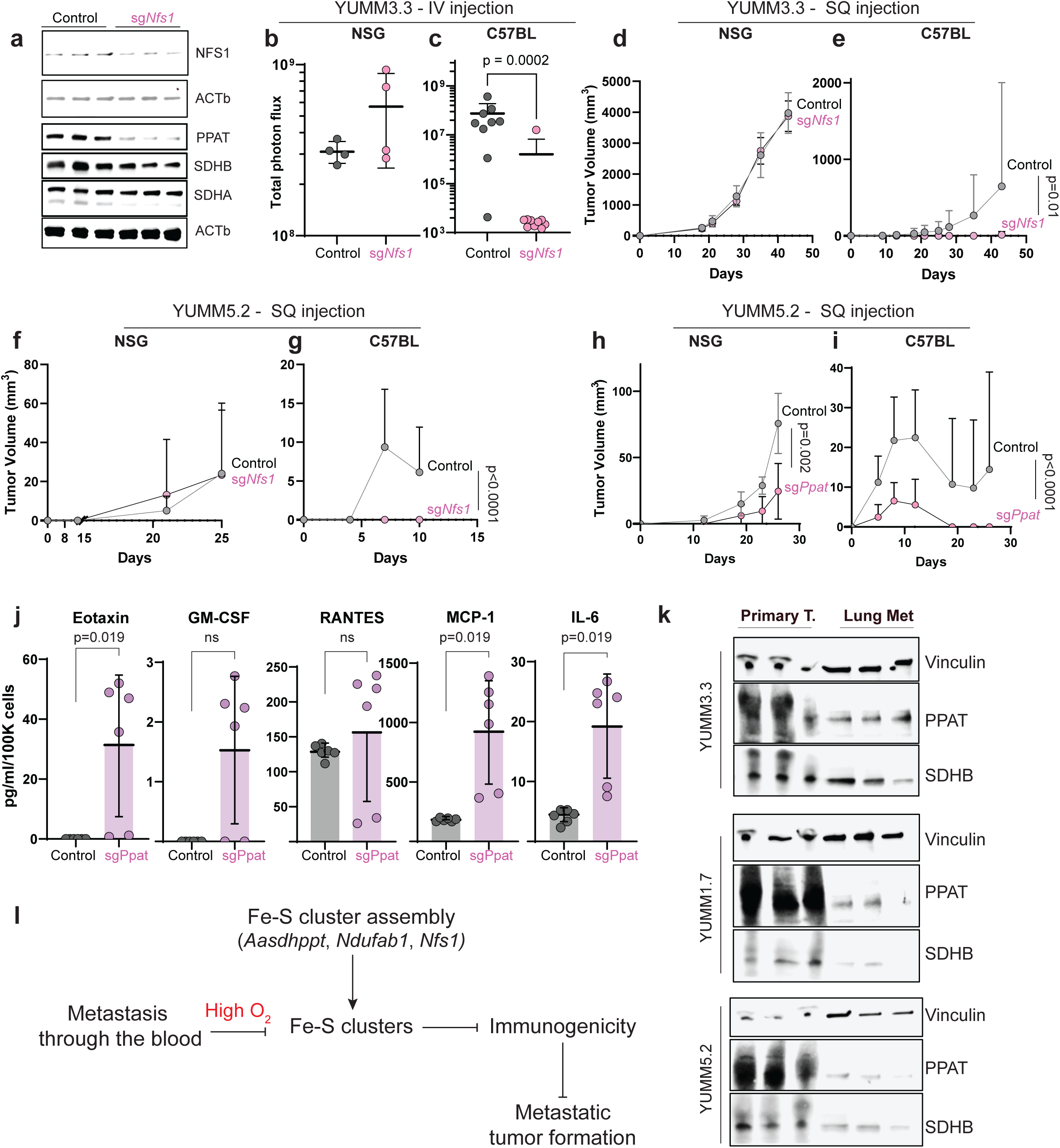
Reduced *Nfs1* function increases immunogenicity and iron-sulfur cluster proteins are depleted in melanoma cells during metastasis. **a,** Western blots of NFS1, β-actin (ACTb), PPAT, SDHB, and SDHA protein levels in YUMM3.3 cells transduced with control vector or a pool of sgRNAs targeting *Nfs1* (each lane contains an independently targeted clone). **b-c,** Overall cancer burden (total bioluminescence flux from visceral organs) in NSG (**b**) or C57BL (**c**) mice intravenously injected with *Nfs1-*depleted or control YUMM3.3 melanoma cells (one experiment with 4-10 mice per genotype). **d-g,** Subcutaneous tumor volumes in NSG (**d, f**) or C57BL (**e, g**) mice injected with *Nfs1-*depleted or control YUMM3.3 (**d, e**) or YUMM5.2 (**f, g**) melanoma cells (one experiment per melanoma with 4-10 mice per genotype, representative of two experiments per melanoma total). **h-i,** Subcutaneous tumor volumes in NSG (**h**) or C57BL (**i**) mice injected with *Ppat-*depleted or control YUMM5.2 melanoma cells (data from one experiment with 5-10 mice per genotype). **j**, Levels of inflammatory cytokines by ELISA analysis in the medium in which *Ppat-*depleted or control cells were cultured (one experiment with 6 cultures per treatment per genotype). **k,** Western blots showing the levels of Vinculin, PPAT and SDHB protein in primary tumors or early lung metastatic nodules that spontaneously arose in C57BL mice subcutaneously injected with YUMM3.3, YUMM1.7 or YUMM5.2 melanoma cells (one experiment, each lane per tumor site is from a different mouse). **l,** Fe-S cluster proteins, including PPAT, are depleted during metastasis due to high oxygen levels in the blood and in certain metastastic sites, leading to increased expression of PAF and other inflammatory cytokines, and increasing immunogenicity. Each dot represents a different mouse (b and c) or culture (j). Data represent mean ± standard deviation. Statistical significance was assessed using Mann-Whitney tests (**b-c** and **j**) followed by Holm-Sidak’s multiple comparisons adjustments (**b-c** and **j**). nparLD tests followed by Benjamini-Hochberg’s multiple comparisons adjustments (**d-i**), or Students’ *t*-tests followed by Holm-Sidak’s multiple comparisons adjustment (j). All statistical tests were two-sided.

**Extended Data Figure 9.**
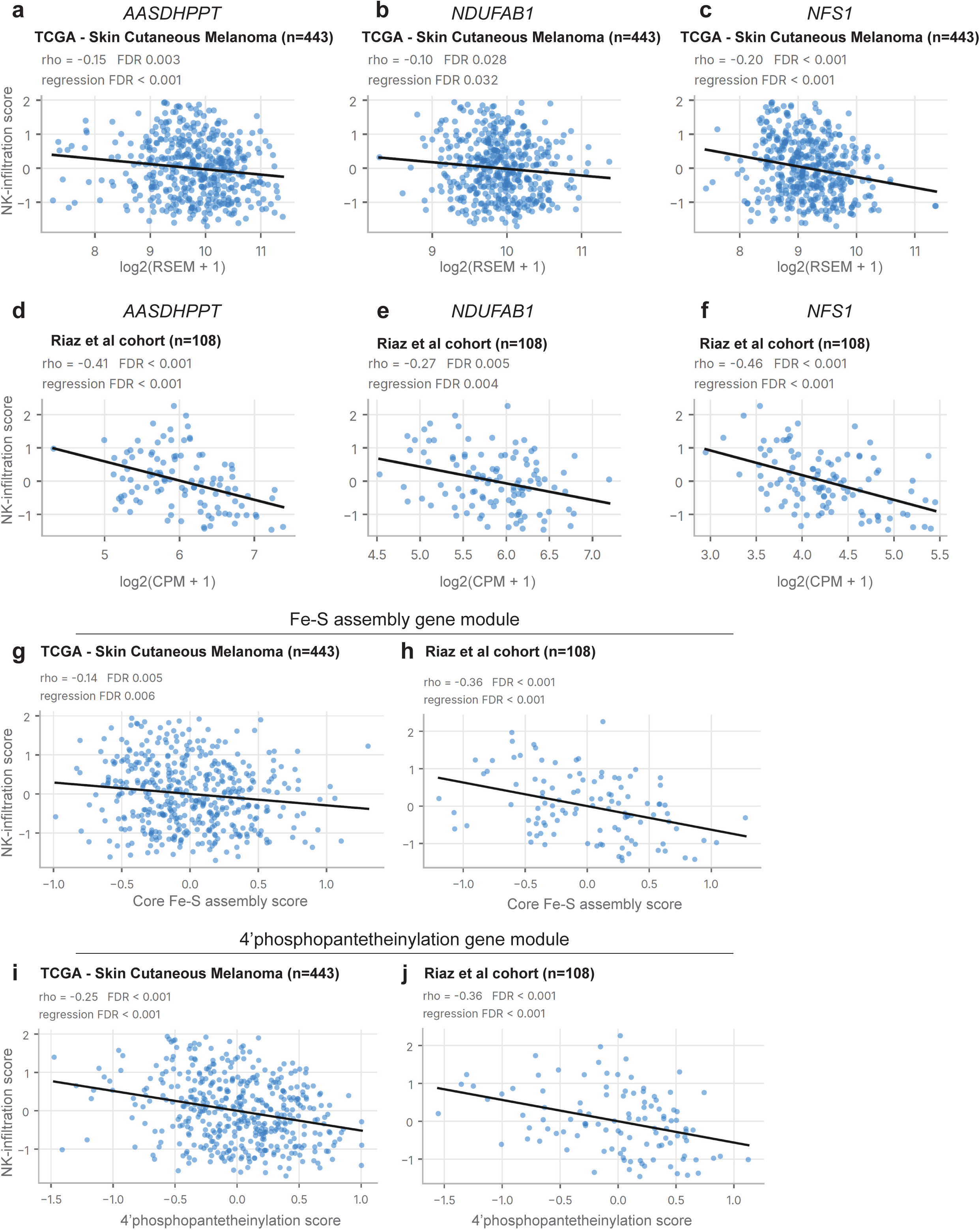
*AASDHPPT*, *NDUFAB1*, *NFS1,* Fe-S cluster assembly genes, and 4’phosphopantetheinylation genes are negatively correlated with NK cell infiltration in human melanomas. **a-f**, Correlation between NK cell infiltration score based on a 20 gene NK cell signature (62) and expression of *AASDHPPT* (**a, d**), *NDUFAB1* (**b, e**) or *NFS1* (**c, f**) in bulk RNA-sequencing data from human melanomas in the TCGA-Skin Cutaneous Melanoma database (SKCM; **a-c**; n=443 primary and metastatic tumor samples from 441 patients; log2(RNAseq by Expectation-Maximization + 1)) or an independent cohort (63) (**d-f**; n=108 biopsies from 64 patients; log2(Counts Per Million + 1)). **g-j,** Correlation between NK cell-infiltration score and the Fe-S cluster assembly score based on 17 genes that are required for Fe-S cluster assembly in mitochondria (**g, h**) or the 4’-phosphopantetheinylation score based on 6 genes that are required for 4’-phosphopantetheinylation of ACP (**i, j).** Both scores are the mean of z-scores for the genes in each gene set in the TCGA-SKCM (**g, i**) or Riaz *et al*. cohort (**h, j**). Each dot represents one specimen and the line shows the linear trend. Spearman correlation coefficients (rho) and false discovery rates (FDR; i.e. Benjamini-Hochberg’s multiple comparisons adjusted p-values across the five comparisons per dataset) are shown. The regression FDR is the FDR of the association in a linear regression model that was also adjusted for age, sex, tumor site and body region (TCGA-SKCM) or treatment time point (Riaz et al.). All statistical tests were two-sided. One on-treatment biopsy from the Riaz *et al*. cohort was excluded as a transcriptional outlier (see Methods).

**Extended data table 2.** Markers used to identify immune cell populations by flow cytometry.

| **Cell population** | **Markers** |
|---|---|
| T Cells | CD45<sup>+</sup> CD3<sup>+</sup> |
| CD4+ T Cells | CD45<sup>+</sup> CD3<sup>+</sup> CD4<sup>+</sup> |
| CD8+ T Cells | CD45<sup>+</sup> CD3<sup>+</sup> CD8<sup>+</sup> |
| B Cells | CD45<sup>+</sup> CD3<sup>-</sup> B220<sup>+</sup> |
| Macrophages | CD45<sup>+</sup> CD11b<sup>+</sup> F4/80<sup>+</sup> |
| Dendritic Cells | CD45<sup>+</sup> CD11b<sup>+</sup> CD11c<sup>+</sup> |
| Regulatory T Cells | CD45<sup>+</sup> CD3<sup>+</sup> CD4<sup>+</sup> CD25<sup>+</sup> |
| Monocytic-Myeloid Derived Suppressor Cells (MDSC) | CD45<sup>+</sup> B220<sup>-</sup> CD11b<sup>+</sup> LY6C<sup>+</sup> LY6G<sup>-</sup> |
| Granulocytic-MDSC | CD45<sup>+</sup> B220<sup>-</sup> CD11b<sup>+</sup> LY6C<sup>+</sup> LY6G<sup>+</sup> |
| Total Neutrophils | CD45<sup>+</sup> B220<sup>-</sup> CD11b<sup>+</sup> LY6G<sup>+</sup> |
| Natural Killer Cells | CD45<sup>+</sup> CD3<sup>-</sup> B220<sup>-</sup> NK1.1<sup>+</sup> CD49b<sup>+</sup> |

**Extended Data Table 8:**
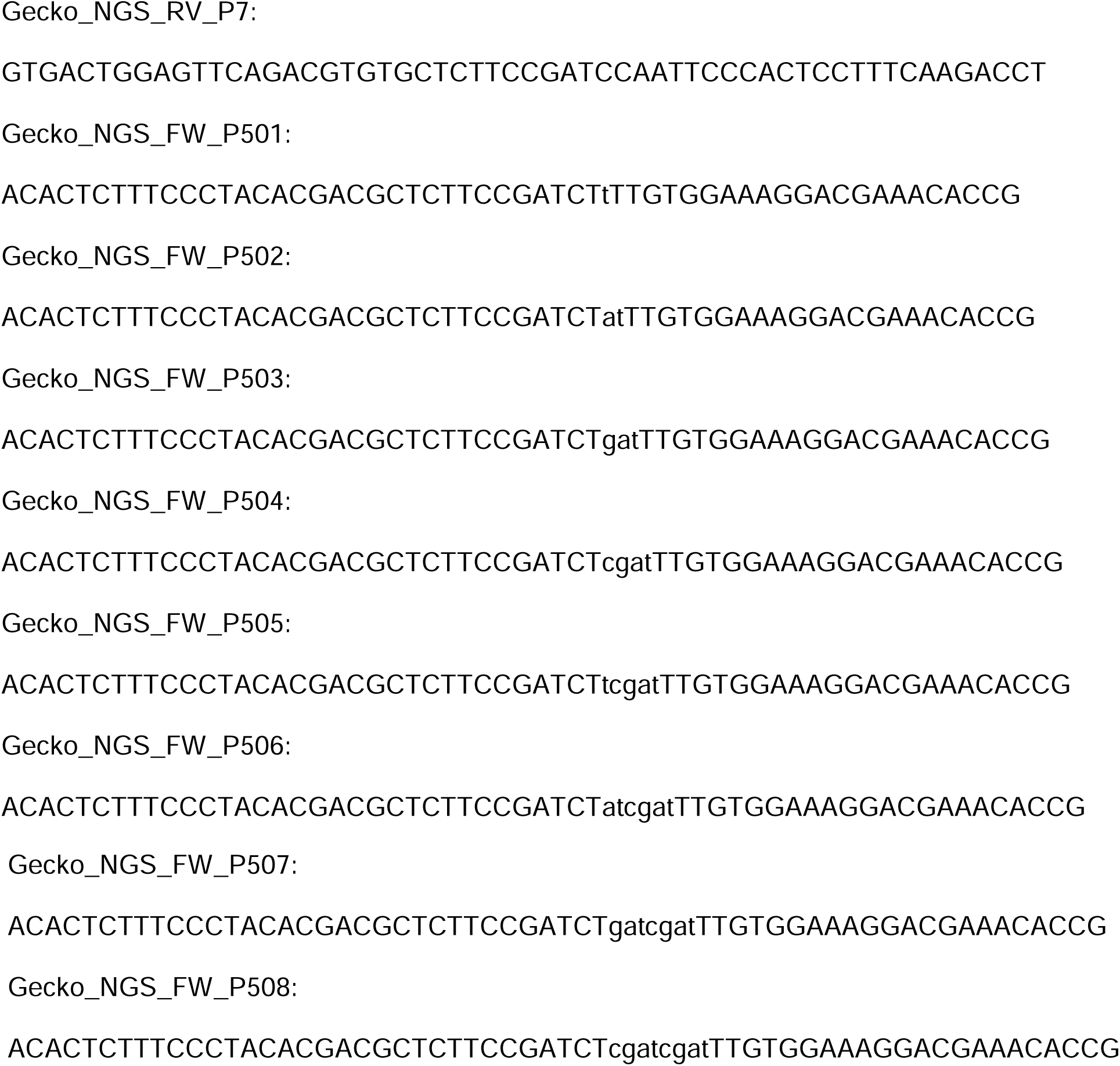
PCR primers for amplification of guide RNAs in melanoma cells.

## METHODS

### Mouse studies

Mouse experiments complied with all relevant ethical regulations and were performed according to protocols approved by the Institutional Animal Care and Use Committee at UT Southwestern Medical Center (protocol 2016-101360). Mice were fed standard chow (Inotiv 2916) ad libitum. Melanoma cell suspensions were injected subcutaneously or intravenously in Leibowitz’s 15 medium (21083-027, Life Technologies) plus 1% penicillin/streptomycin (SV30010, Fisher Scientific) and 10mM HEPES (pH 7.4; SH3023701, Fisher Scientific).

Mouse melanomas were transplanted into 4 to 8-week-old male and female NOD.CB17-*Prkdc^scid^ Il2rg^tm1Wjl^*/SzJ (NSG) mice or 6 to 8-week-old male and female C57BL/Ka mice. Subcutaneous injections were performed in the right flank in a final volume of 100 μl with 10^3^ -10^5^ cells per injection in NSG mice and 10^4^ -3 x 10^6^ cells per injection in C57BL mice, unless otherwise specified. Subcutaneous tumor diameters (height and width) were measured every few days with calipers until endpoint. Tumor volumes were calculated based on the formula for ellipsoid objects: height x width^2^ x 4/3π. The endpoint for subcutaneously injected mice was determined by the tumor reaching a maximum diameter of 2 cm or by mutant tumors beginning to regress. Metastatic disease burden was evaluated by bioluminescence imaging of visceral organs (see details below). Unless otherwise specified, intravenous injections were performed by injecting 10^3^ -10^5^ cells per injection in NSG mice or 5 x 10^4^ -3 x 10^5^ mouse melanoma cells into the tail veins of C57BL mice. Intravenously injected NSG mice were killed 14-21 days after injection and C57BL mice were killed 30-40 days after injection.

To study the ability of melanoma cells to extravasate, persist, and proliferate in the lung, NSG and C57BL mice were injected intravenously with 200,000 YUMM3.3 mouse melanoma cells. Mice were killed for analysis at a series of time points: 15 minutes, 1 hour, 4 hours, 24 hours, 2 days, 5 days, 10 days, 15 days, and 30 days. Melanoma burden in the lung was measured at each time point by bioluminescence imaging as detailed below. For intratumor PAF injections, subcutaneous tumors were grown to approximately 1 cm in diameter, then ∼50 uL of PBS or PAF solution (2 µM or 10 µM, diluted in PBS) was injected directly into the tumor. For in vivo Rupatidine, Apafant, or IACS-010759 treatment, 200 mg Rupatidine, 100 mg Apafant, or 50 mg IACS-010759 were first resuspended in 5mL DMSO, mixed with 5mL Kolliphor (Sigma-Aldrich C5135-500G), vortexed thoroughly, and then diluted in 40 mL 5% Dextrose water. 30mg H-151 was dissolved in a total of 20 mL DMSO-Kolliphor-Dextrose water mix using the same protocol. Before subcutaneous injections, melanoma cells were treated in culture with 550 nM rupatidine, 20 nM apafant, 1 µM H-151, or DMSO for 48 hours. Following subcutaneous injections, 40 mg/kg Rupatidine, 20 mg/kg Apafant, 10 mg/kg IACS-010759, or 8 mg/kg H-151 were injected intraperitoneally once a day. Vehicle injections of DMSO-Kolliphor in 5% Dextrose water were performed in control mice for each drug.

### Bioluminescence imaging

Metastatic disease burden was assessed by bioluminescence imaging (all melanomas stably expressed luciferase). Five minutes before performing bioluminescence imaging, mice were injected intraperitoneally with 100 μl of PBS containing D-luciferin monopotassium salt (40 mg/ml; Biosynth, L8220), then mice were anaesthetized with isoflurane, the visceral organs were surgically removed and imaged using an IVIS Imaging System 200 Series (Caliper Life Sciences) with Living Image software (Perkin Elmer). The exposure time was set to ‘auto’, and ranged from 0.5 to 60 s, depending on the maximum signal intensity, to avoid saturation of the luminescence signal. To measure background luminescence, visceral organs from a negative control mouse not transplanted with melanoma cells were imaged. The bioluminescence signal (or total photon flux) was quantified with ‘region of interest’ measurement tools in Living Image software. Metastatic disease burden was calculated as observed total photon flux across all organs minus background total photon flux in negative control mice. Data were then normalized to the control mice as indicated in figure legends.

### Depletion of immune effector cells

To deplete immune cells, mice were intraperitoneally injected with anti-Ly6G to deplete neutrophils (300 µg/mouse/injection Bio X Cell #BE0075-1), anti-Ly6C to deplete MDSCs (100 µg/mouse/injection, Bio X Cell #BE0203), anti-CD3e to deplete T cells (200 µg/mouse/injection Bio X Cell #BE0001-1FAB), anti-NK1.1 to deplete NK cells (25 µg/mouse/injection Bio X Cell #BE0036) or corresponding isotype control antibodies. The antibody injections were performed two days before melanoma cell transplantation, on the day of melanoma cell transplantation, and every three days subsequently. At endpoint, depletion of these cell populations in the spleen or in tumors was assessed by flow cytometry, as detailed below.

### Cell culture

YUMM 1.7 (*Braf^V600E/+^; PTEN^-/-^; Cdkn2^-/-^*), YUMM3.3 (*Braf^V600E/+^; Cdkn2^-/-^*), and YUMM5.2 (Braf^V600E/+^ p53^-/-^) mouse melanomas (67) were obtained from, and authenticated by, the American Type Culture Collection (ATCC). Cell lines were confirmed to be mycoplasma-free using the MycoAlert detection kit (product LT07-318, Lonza). YUMM1.7, YUMM 3.3, and YUMM5.2 were transfected with dsRed2 and luciferase (dsRed2-P2A-Luc) so that the cells could be identified and quantified by flow cytometry and bioluminescence imaging. The cells were cultured in DMEM high-glucose (product 11965118, Thermo Fisher Scientific) supplemented with 10% fetal bovine serum (FBS product: 900-108-500, GeminiBio), 1% penicillin/streptomycin, 1mM sodium pyruvate (S8636-100ML, Sigma-Aldrich), 0.1 mM non-essential amino acids, (SH30238.01, Fisher Scientific), and 10mM HEPES buffer (SH3023701, Fisher Scientific). The medium was replenished every 2-3 days. For injection into mice, cells were trypsinized using Trypsin-EDTA (0.25%; product 25300054, Thermo Fisher Scientific) for 2 to 3 minutes, then dissociated with gentle trituration to make single-cell suspensions, washed at least three times with PBS, counted using a hemocytometer or ViCell Counter, and then injected into mice as described above.

To test clonogenic potential, single cells from culture or from subcutaneous tumors were sorted, 1 cell per well, into 96-well Corning Costar Ultra-low attachment plates (Fisher Scientific 07-200-603) containing DMEM high-glucose (product 11965118, Thermo Fisher Scientific) supplemented with 10% FBS and 1% penicillin/streptomycin. Two to three weeks later, the percentage of wells that contained colonies (spheroids) was assessed by microscopy. To analyze cells in these colonies by flow cytometry, spheroids were gently mechanically dissociated, then filtered through a 40-μm mesh to obtain single-cell suspensions.

To test proliferative potential, ∼10,000 cells per well were seeded into 24-well plates. Eight to 12 hours after initial seeding, cells in a reference plate were fixed for 15 minutes in 4% paraformaldehyde, stained with DAPI, and cells were counted using a 4-channel Celigo Cell Imaging Cytometer. Other cultures were harvested and counted after 2-5 days culture in 1 μM liproxstatin, 1 μM ferrostatin, 550 nM rupatidine, 20 nM apafant, 1 μM deferasirox, 2-10 μM PAF, or vehicle control (DMSO or PBS).

To culture in low oxygen, we placed the cell culture plates inside gas-tight chambers. We flushed these chambers with 1% oxygen, 6% carbon dioxide, and balance nitrogen with a minimum of 40 psi pressure for at least 1.5 minutes before tightly sealing the plates. The sealed chambers were incubated at 37°C and flushed with the same 1% oxygen gas mixture at least every other day.

### CRISPR screen

First, we used the WaterMelon barcoding library (68) to determine the percentage of melanoma cells that survived in the lung of C57BL or NSG mice after intravenous injection. We found that after 100,000 cell injections, approximately 5% and 15% of melanoma cells survived in C57BL and NSG mice, respectively. The CRISPR screen library included ∼22,000 sgRNAs. Therefore, to aim for at least 35 surviving copies of each sgRNA in the target organ after intravenous injection (not factoring in positive or negative effects on melanoma survival/proliferation/metastasis), we needed to inject at least 700 melanoma cells carrying each sgRNA into C57BL mice or 240 melanoma cells carrying each sgRNA into NSG mice:

• (22,000 sgRNAs x 700 copies)/100,000 cells/mouse = 154 C57BL mice

• (22,000 sgRNAs x 240 copies)/100,000 cells/mouse = 53 NSG mice

We then generated lentivirus particles in HEK293FT cells using a previously generated sgRNA library against 2,866 metabolic genes (22). The library contained 6-8 sgRNAs per gene, along with 50 non-targeting control sgRNAs, cloned into the lentiCrisprv2 vector. We then transduced YUMM3.3 mouse melanoma cells with a multiplicity of infection less than 0.3 to minimize the chances of cells being infected with more than one sgRNA. We let the cells recover for a day and then cultured with 3-5 µg/mL puromycin for 2 days to eliminate uninfected cells. We then intravenously injected 100,000 cells per mouse into each of 155 C57BL and 55 NSG mice, simultaneously freezing down 100 million input cells. We harvested the lungs and livers from these mice 15 days (NSG) or 31-33 days (C57BL) later and extracted DNA from the whole organs using methods described previously (69). We extracted DNA from input cells using the Dneasy Blood and Tissue Kit (QIAGEN). We then performed 6-8 independent 20-cycle PCRs per sample (sequencing primers are listed in Extended Data Table 5) to amplify the guide RNA regions. We performed a second-step PCR to add index and sequencing primers using Multiplex Oligos for Illumina Dual Index Primer Set (NEB E7600S), and tagged each group (input, NSG lung, NSG Liver, C57BL Lung, or C57BL liver) with a different combination of i5 and i7 primers. We then pooled all the PCR products in each group and sequenced using an Illumina NextSeq 2000 sequencer to generate 100-bp paired-end raw reads.

To analyze the CRISPR screen data, we used Model-based Analysis of Genome-wide CRISPR/Cas9 Knockout (MAGeCK) (70). Raw read quality was checked using FastQC 0.11.8, barcodes were trimmed off using TrimGalore 0.6.4, trimmed raw reads were mapped to the sgRNA reference sequences using Bowtie2 2.5.0, mapped reads were quality-filtered and sorted using SAMtools 1.18. The filtered, mapped reads were counted, normalized, and differential tests were performed using MAGeCK v0.5.9. to determine fold changes and FDR values for each gene (an average for each sgRNA targeting the same gene) in each organ (lung or liver) or mouse strain (C57BL or NSG) as compared to input cells.

For the secondary screens, we cloned a subset of sgRNAs from the primary library into an unedited lentiCRISPRv2 vector. To achieve this, we acquired synthesized double-stranded oligos from IDT (Integrated DNA Technologies), inserted into the lentiCRISPRv2 vector using HiFi DNA Assembly Enzyme (NEB E2621S). The vector library was then electroporated into, and amplified in, Endura competent cells (Lucigen 60242-2) according to the manufacturer’s recommendations. The cloning efficiency of the library was tested by sequencing and subsequently used in secondary and tertiary screens for YUMM3.3 and YUMM1.7 cells, respectively, as described above. Since the library for secondary and tertiary screens contained about 16 times fewer sgRNAs (∼1350) as compared to the primary screen (∼22,000), we were able to use fewer mice:

• (1350 sgRNAs x 3500 copies)/100,000 cells/mouse = 48 C57BL mice

• (1350 sgRNAs x 1200 copies)/100,000 cells/mouse = 17 NSG mice

Thus, we intravenously injected 100,000 YUMM3.3 or YUMM1.7 cells into 50 C57BL or 20 NSG mice for secondary and tertiary screens and analyzed as described above.

### Gene targeting in mouse melanomas

To engineer loss-of-function mutations into *Aasdhppt*, *Ndufab1*, or *Ppat* genes in mouse melanoma cells, we individually subcloned the sgRNAs below, or non-targeting control sgRNAs (22), into lentiguide.puro (which did not contain Cas9) or lentiblastv2 (which did contain Cas9) vectors as described previously (71). We produced lentiviral particles from each vector using HEK293FT cells. To target *Aasdhppt* or *Ndufab1*, we transduced melanoma cells with individual sgRNAs. To target *Ppat* and *Nfs1*, we used a pool of sgRNAs. After transduction, we selected the cells for puromycin or blasticidin resistance for 3-4 days. When generating *Aasdhppt*-deficient or *Ndufab1*-deficient cells, we avoided Cas9 protein immunogenicity by transiently transfecting the antibiotic-selected cells with the lentiCas9-GFP vector and sorting GFP^+^ cells by flow cytometry 48 hours after transfection. To identify *Aasdhppt* and *Ndufab1* mutant clones, we seeded 96 well plates with 1 cell per well, allowed the cells to form colonies and then screened the colonies via sanger sequencing to confirm the presence of bi-allelic frameshift deletions. We then used western blotting to confirm clones that lacked AASDHPPT or NDUFAB1 protein.

During selection and maintenance, we cultured these cells and non-targeted controls, with puromycin to select for transfected cells and in low oxygen to minimize effects of mitochondrial dysfunction on survival and proliferation. To target *Nfs1 or Ppat*, we transfected melanoma cells with pools of sgRNAs cloned into lentiblastv2 in three independent cultures and then performed western blots to confirm NFS1 or PPAT depletion. The *Ppat* mutant lines and non-targeted control cells all contained Cas9. During antibiotic selection and maintenance, we cultured sg*Nfs1* and control cells in low oxygen while sg*Ppat* and control cells were cultured with hypoxanthine to promote the survival and proliferation of cells with impaired Fe-S cluster assembly due to NFS1 depletion or de novo purine synthesis due to PPAT depletion. The sgRNAs that we used to target *Aasdhppt*, *Ndufab1*, *Nfs1*, or *Ppat* as well as the non-targeting control sgRNAs were:

sgNTC_320 ACAGGTAGGTCAGCAGGAGC

sgNTC_657 CCAAGAGCACAACTCAGAAA

sgNTC_1394 GAAACGAGCTCTGGAAAGCC

sgAasdhppt_1 GATGCGGTCTATCCAGCCGG

sgAasdhppt_2 GCAGACGGATATGATCCCAA

sgAasdhppt_5 CGTGTTTGCCCGCGACGCCA

sgAasdhppt_6 AGTTCTTGCTGCAGAACCTG

sgNdufab1_1 GTTACCAAATTCGTCTTCCA

sgNdufab1_2 AGTCACCTGCGCGAGCGCCA

sgNdufab1_3 GCAGAGGACACGAGACGCCA

sgNdufab1_4 AAGGCGGACTGCAGAGCCCC

sgPpat_1 AAGGTCTAACGGAGACCCAG

sgPpat_3 GGAGGAGTTGGGGATCCGCG

sgPpat_4 CAAACACACCACATTCCTCG

sgPpat_7 TTCCAGCTCACACTTTCCCG

sgNfs1_1 AGAGGAGGTGGACTACACGG

sgNfs1_4 AGGGCCTCCACACGTACCCG

sgNfs1_6 TGAGTTGGCACAACAAGAGA

### Isolation and analysis of immune cells or melanoma cells by flow cytometry

Subcutaneous tumors were dissected, chopped up, and enzymatically dissociated in 200 U/ml collagenase IV (Worthington) and DNase (50-100 U/ml) for 20 minutes at 37^°^C. The cells were then gently triturated and filtered through a 40-μm cell strainer to obtain single-cell suspensions.

All antibody staining was performed for 20 minutes on ice, followed by washing with Hank’s Buffered Salt Solution (HBSS) and centrifugation at 200xg for 5 min. Cells were stained with fluorochrome-conjugated antibodies against mouse CD45 (APC-Cy7 or PE, Biolegend 103106), CD11b (FITC or APC-780, eBiosciences 47-0112-82), Ter119 (Brillant Violet 510, BD Biosciences BDB563995), F4/80 (APC, BioLegend 123116), CD11c (FITC, BioLegend 117306), CD3 (FITC or APC-Cy7, Biolegend 100222), CD8a (APC, BioLegend 100712), CD4 (PECy7, BioLegend 100422), CD25 (Brilliant Violet 421, BioLegend 102034), B220 (PE, BioLegend 103232), NK1.1 (PE or AF700, BioLegend 156512 or Tonbo 150-5941), Ly6C (BV421, BD 562727), and/or Ly6G (PE-Cy7, Biolegend 164504). To assess the levels of Major Histocompatibility Complex I or NKG2D ligands on the surface of melanoma cells, the cells were stained with fluorochrome-conjugated antibodies against mouse H-2kb (APC, BioLegend 116518), β2-microglobulin (APC, BioLegend 154506), Rae-1 (APC, R&D systems FAB17582A), MULT-1 (PE or AF405, R&D systems, FAB2588P or FAB2588V), or H60 (AF488, R&D systems, FAB1155G). To assess mitochondrial mass, cells were stained with mitotracker green (Thermo Scientific M7514). After staining, the cells were washed and resuspended in staining medium (Leibowitz’s L15 medium with 0.1% bovine serum albumin, 10mM HEPES, and 1% Penicilin/Streptomycin) with the viability dye propidium iodide (for immune cell panels) or DAPI (for melanoma cells) and analyzed using FACS Aria 4, FACS Lyric, or FACS Aria Fusion flow cytometers (BD Biosciences). The flow cytometry gates and marker combinations used to identify each immune cell population are shown in Extended Data Figure 1. FlowJo10 software was used for all analyses.

### NK cell cytotoxicity assay

*Aasdhppt*-deficient, *Ndufab1*-deficient, and control YUMM3.3 melanoma cells were seeded at 12,000 cells per well in flat-bottom 96-well plates and allowed to adhere overnight. Splenic NK cells from wild-type mice were activated ex vivo with recombinant murine IL-15 (10 ng/mL) for 24 h, washed, and added at a nominal effector-to-target ratio of 5:2. Cells were co-cultured for 6 h at 37°C. Floating cells were collected and combined with adherent cells recovered from the same well by trypsinization. Cells were stained with anti-mouse NK1.1 and propidium iodide (PI) and analyzed by flow cytometry. For each genotype, NK-specific killing was calculated by subtracting the mean percentage of PI-positive melanoma cells in monoculture wells from the mean percentage of PI-positive melanoma cells in matched co-cultures and dividing by the mean percentage of PI-negative cells in those wells to control for differences among melanomas in viability in culture (NK-specific killing (%) = [(% dead cells in NK co-culture − % dead in monoculture) ÷ % alive in monoculture] × 100%).

### Measuring levels of reactive oxygen species in melanoma cells

To measure levels of reactive oxygen species, cultured melanoma cells were trypsinized, washed with HBSS, resuspended in 200 µL of the relevant dye (Cell Rox Deep Red, 1:500 in HBSS, Fisher Scientific C10422; Cell Rox Green, 1:500 in HBSS, Fisher Scientific C10444; or BODIPY™ 581/591 C11, 1:200 in HBSS, Fisher Scientific D3861) and placed at 37°C in a shaker for 30 minutes. After incubation, the cells were washed, resuspended in 100 – 200 µL of staining medium with the viability dye DAPI and analyzed by flow cytometry.

### Bulk RNA sequencing

100,000-150,000 melanoma cells were seeded into 6 cm dishes and cultured in low or atmospheric oxygen for 3 days. Each plate was washed with at least 5mL PBS and cell lysates were collected in 500 µL Trizol (Invitrogen 15596026). RNA was extracted using the manufacturer’s recommended chloroform-isopropanol method. Genomic DNA was eliminated using Heat&Run Kit (Fisher Scientific 80200-50). cDNA libraries were generated from 1 µg RNA per sample, using the SMARTer Stranded Total RNA-Seq Kit v2 -Pico Input Mammalian (Takara Bio 634358) and indexed using Takara Bio 634752. Library fragment size was measured using D1000 Screen Tape (Agilent 5067-5582) and libraries were quantified using the Qubit dsDNA high sensitivity assay kit (Invitrogen). Libraries were sequenced using an Illumina NextSeq 2000. The quality of RNA-seq raw reads was checked using FastQC 0.11.8. Raw reads were mapped to the Ensembl GRCm38 mouse reference genome using STAR 2.7.9a. Mapped reads were quantified using HTSeq 0.9.1. Quantified mapped reads were normalized and gene expression levels were measured as fragments per 1000 exonic bases per million mapped reads (FPKMs) using DESeq2 1.30.0 with R 4.5.0. Differential expression was assessed using DESeq2 1.30.0 and heatmaps were generated in GraphPad Prism v11 by dividing the normalized read counts of each gene by that gene’s mean across samples.

### Single-cell RNA sequencing of subcutaneous and circulating melanoma cells

Patient-derived dsRed-tagged-M405 melanoma cells were subcutaneously transplanted into four NSG mice. Subcutaneous tumors and blood were collected when the tumors reached 2.3 to 2.5 cm in diameter. Primary tumors were minced and digested in 200 u/mL Collagenase IV, 50u/mL DNase, and 5mM CaCl_2_ in HBSS for about 20 minutes. Blood samples were mixed with Ficoll (4:3 Blood:Ficoll) and centrifuged at room temperature at 400 x g for 40 minutes with no deceleration of the centrifuge. The top layer was collected for antibody staining.

Cells were stained with directly conjugated antibodies against mouse CD45 (APC, Tonbo 20-0451-U100), mouse CD31 (APC, Biolegend 102410), mouse Ter119 (APC, Biolegend 116212) and human HLA-A, B, C (FITC, BD Pharminigen 555552). To distinguish the mice from which each sample originated, samples from the same mouse were tagged with TotalSeq B anti-human Hashtag antibodies: mouse 1, TotalSeq-B0251, BioLegend 394631; mouse 2, TotalSeq-B0252, BioLegend 394633; mouse 3, TotalSeq-B0253, BioLegend 394635; mouse 4, TotalSeq-B0254, BioLegend 394637. Human melanoma cells were isolated as cells that were positive for HLA and DsRed as well as negative for mouse endothelial and hematopoietic markers. Cells from all 4 mice were combined for sequencing but were barcoded to distinguish which cells were from which mice.

Libraries were generated using Chromium Next GEM Single Cell 3’ Kit v3.1 (10X Genomics, 1000269) and Dual Index kit TT Set A (10X Genomics, 1000215), following the manufacturer’s instruction. Barcode libraries for the Hashtag antibodies were generated using the 3’ Feature Barcode Kit (10X Genomics, 1000262), and Dual Index Kit NT (10X Genomics, 1000242), following the manufacturer’s instructions. Library fragment size was measured using D1000 Screen Tape (Agilent) and libraries were quantified using the Qubit dsDNA high-sensitivity assay kit (Life Technologies). Samples were sequenced with paired-end 28bp (read1) + 10bp (index1) + 10bp (index2) + 90bp (read2) following 10xGenomics’ instructions.

Cell Ranger single cell software suite (version 6.1.2; <u>Cell Ranger | Official 10x Genomics</u> <u>Support</u>) was used to perform sample demultiplexing, alignment, Unique Molecular Identifiers (UMI) counting, and initial filtering of cells. Cell quality filtering, normalization, sample integration, clustering, gene expression, and data visualization were analyzed using the Seurat package (version 5.3.0; <u>Tools for Single Cell Genomics • Seurat</u>) with R 4.4.0. Cells were first filtered to have 1000 to 10,000 detected genes, 2000 to 100,000 UMI counts, and less than 25% of total UMIs mapping to the mitochondrial genome. After quality filtering, 4,257 cells with 22,293 UMIs and 4,887 genes per cell, and 21,222 genes in total were detected for the M405 CTC sample. 3,986 cells with 18,826 UMIs and 3,946 genes per cell, and 20,131 genes in total were detected for the M405 SQ sample. The numbers of detected cells, UMIs, and genes were comparable between samples. Cells were then analyzed using Seurat’s FindMarkers function to identify differentially expressed genes between the two samples and AddModuleScore function to identify a module score per gene set per cell.

### Proteomic analysis

20,000-50,000 melanoma cells were seeded into 6 cm dishes and cultured in low or atmospheric oxygen for 5 days. The culture medium was replenished on day 3. Then, each plate was washed with at least 5mL PBS and cell lysates were collected in 200 µL RIPA buffer (Fisher Scientific AAJ63306AP) containing protease inhibitor cocktail (Sigma-Alrdich 04693159001) and PhosSTOP^TM^ (Roche 04906845001). Protein content was determined using the Pierce^TM^ BCA Protein Assay Kit (23227, Thermo Scientifc).

Five percent sodium dodecyl sulfate (SDS) was added to each 25 µg protein sample to bring the total volume up to 50 µL. Samples were digested overnight using an S-Trap (Protifi) with 1 µg trypsin (Pierce) following reduction with dithiothreitol (DTT) and alkylation with iodoacetamide (Sigma–Aldrich). Following peptide elution and solid-phase extraction cleanup with an Oasis HLB micro elution plate (Waters), the resulting peptides were reconstituted in 10 µL of 2% (v/v) acetonitrile (ACN) and 0.1% trifluoroacetic acid in water. 2 µL of each sample were injected onto a Q Exactive HF mass spectrometer (Thermo) coupled to a Thermo Neo Vanquish nanoHPLC (Thermo). Samples were injected onto a 75 µm, 15-cm long EasySpray column (Thermo ES75150PN) and eluted with a gradient from 0-28% buffer B over 90 min (the balance of the mobile phase is buffer A). Buffer A contained 2% (v/v) ACN and 0.1% formic acid in water, and buffer B contained 80% (v/v) ACN, 10% (v/v) trifluoroethanol, and 0.1% formic acid in water. The mass spectrometer was operated in positive ion mode with a source voltage of 2.5 kV and an ion transfer tube temperature of 300°C. MS scans were acquired at 120,000 resolution in the Orbitrap and up to 20 MS/MS spectra were obtained in the ion trap for each full spectrum acquired using higher-energy collisional dissociation (HCD) for ions with charges 2-8. Dynamic exclusion was set for 20 s after an ion was selected for fragmentation.

We normalized raw intensity values for each protein using the relative log expression (RLE) method, imputed zero values using half of the minimum values of normalized proteins, and log2-transformed the normalized values to perform generalized linear modeling followed by Wald tests for differences between samples and Benjamini-Hochberg’s multiple comparisons adjustments for statistical significance. Analysis was performed using the Omics Data Analyzer 2.2 developed by the Morrison Lab (72) (https://git.biohpc.swmed.edu/CRI/ODA). Protein set over-representation analysis was performed using clusterProfiler 4.16.0 with Gene Ontology’s Molecular Function (GO-MF) database.

### Metabolomic analysis

50,000-100,000 melanoma cells were seeded into 10cm dishes and cultured for 3-5 days. Samples were extracted in 80% methanol in water and analyzed by liquid chromatography-mass spectrometry as described previously (72, 73). Data were acquired on a Thermo Scientific Orbitrap Exploris 480 mass spectrometer (ThermoScientific, Bremen, DE) coupled to a Vanquish Flex ultra-high performance liquid chromatography module. Separation was achieved with a Millipore ZIC-pHILIC column (150 x 2.1 mm) and a binary solvent gradient of 10mM ammonium acetate in water (pH 9.8, Solvent A) and acetonitrile (Solvent B). The following gradient was used to separate metabolites: 0-15 minutes, a linear gradient from 90% solvent B to 30% solvent B; 15-18 minutes, hold at 30% solvent B; 18-19 minutes, a linear gradient from 30% B to 90% B; 19-27 minutes, hold at 90% B for re-equilibration. Mass spectra were acquired in both positive and negative polarity and searched against a validated library of 580 metabolites using TraceFinder 5.2 (ThermoScientific, San Jose, CA). All metabolite identities were confirmed by comparing retention times and product ion spectra to the library.

We normalized raw intensity values for each metabolite using the relative log expression (RLE) method, imputed zero values using half of the minimum values of normalized metabolites, and log2-transformed the normalized values to perform generalized linear modeling followed by Wald tests for differences between samples and Benjamini-Hochberg’s multiple comparisons adjustments for statistical significance. Analysis was performed using Omics Data Analyzer 2.2 developed by the Morrison Lab (72) (92) (https://git.biohpc.swmed.edu/CRI/ODA). Metabolite set over-representation analysis was performed using MetaboAnalystR 3.0.3 (74) with the Kyoto Encyclopedia of Genes and Genomes (KEGG) pathway database.

### PAF and Cytokine ELISAs

To perform PAF or cytokine ELISA assays in culture media, ∼10,000 cells were seeded into 24-well plates. Eight to twelve hours after initial seeding, cells in a reference plate were fixed for 15 minutes in 4%paraformaldehyde, then stained with DAPI. The number of cells in each well was determined using a 4-channel Celigo Cell Imaging Cytometer. Cells in other plates were washed at least twice with PBS, cultured for 2-5 days, and then the medium was collected and cell numbers in each well were counted again by imaging cytometry. Absolute PAF or cytokine concentrations in the medium from the melanoma cultures as well as fresh culture medium were determined using PAF Sandwich ELISA (LS Bio LS-F22161) or Bio-Plex Pro Mouse Cytokine 23-plex Assay (Bio-Rad Laboratories M60009RDPD) following the manufacturer’s instructions. The average level of each cytokine in the fresh culture medium was subtracted from the values observed in the conditioned medium. Cytokine levels in each culture were normalized to the average of initial and endpoint cell counts in the same culture.

To determine PAF levels in melanoma cells lysed in culture, cell extracts were scraped in one volume of 50% Methanol-PBS mixture, resuspended with 2 volumes of chloroform, and vortexed thoroughly for a minute. The lipid fraction (bottom) was collected after 15 minutes of centrifugation at 4°C, max speed, dried under nitrogen gas. Samples were diluted in 100-200 µL PBS and PAF levels were determined using the PAF Sandwich ELISA (LS Bio LS-F22161) following the manufacturer’s instructions.

### qRT-PCR analyses of mitochondrial DNA

To measure mitochondrial DNA in melanoma cells, we extracted DNA using the DNeasy Blood and Tissue Kit (QIAGEN) and amplified two mitochondrial DNA loci (mt16S, mtND1 genes) and one nuclear DNA locus (Hexokinase 2; HK2) using Itaq™ Universal SYBR (Bio-Rad 1725124) and the following primers mt-16S_FW: CCGCAAGGGAAAGATGAAAGAC, mt-16S_RV: TCGTTTGGTTTCGGGGTTTC, mt-ND1_FW: CTAGCAGAAACAAACCGGGC, mt-ND1_RV: CCGGCTGCGTATTCTACGTT, HK2_FW: GCCAGCCTCTCCTGATTTTAGTGT, HK2_RV: GGGAACACAAAAGACCTCTTCTGG.

### Western blot analysis

Cultured cells were lysed in RIPA buffer (Fisher Scientific AAJ63306AP) containing protease inhibitor cocktail (Sigma-Alrdich 04693159001) and PhosSTOPTM (Roche 04906845001). Primary tumors or metastatic nodules were homogenized with Lysing matrix D beads (MP biomedicals) using FastPrep-24 5G tissue homogenizer (MP) for 2 cycles of 40 seconds at 4°C. Protein content was determined using PierceTM BCA Protein Assay Kit (23227, Thermo Scientifc). Lysates were then resuspended with 4X Laemmli buffer (Bio-Rad 1610747) with 8% SDS and 10% β-mercaptoethanol. 10 – 20 µg protein were loaded into Mini-PROTEAN® TGX™ Precast Protein Gels (Bio-Rad 4561096 or 4561094) and run together with a colored protein ladder (Bio-RAD 1610375). Blots were probed with the following primary antibodies: anti-lipoic acid, EMD Milipore 437695; anti-AASDHPPT, Proteintech 11244-1-AP; anti-NDUFAB1, Thermo Scientific PA5-89967; anti-phospho-STING, Cell Signaling Technology 72971S; anti-phospho-TBK1, Cell Signaling Technology 5483S; anti-NFS1, Cell Signaling Technology 99136T; anti-Vinculin, Cell Signaling Technology 13901S; anti-phospho-CHK1 2348T, Cell Signaling Technology, anti-phospho-CHK2, Cell Signaling Technology 2197T; anti-PPAT, Proteintech 15401-1-AP; anti-SDHB, Cell Signaling Technology 92649S; anti-SDHA, Proteintech 14865-1-AP, Abcam ab175192; and anti-β-actin, Cell Signaling Technology 8457S) and secondary (peroxidase-labeled anti-rabbit IgG secondary, VWR 5220-033) antibodies. The blots were then incubated with SuperSignal West Dura Substrate (Thermo Fisher Scientific 34075) and detected using a Li-Cor Odyssey digital imager.

### Analysis of human melanoma transcriptomic data

We analyzed two publicly available human melanoma bulk RNA-sequencing datasets.

The first was the Skin Cutaneous Melanoma (SKCM) cohort of The Cancer Genome Atlas (TCGA, PanCancer Atlas), which contained batch-normalized RNAseq by Expectation-Maximization (RSEM) values (Illumina HiSeq RNASeqV2). Age, sex, tumor site (primary, regional lymph node, regional skin or distant metastasis) and body region (extremities, trunk, head and neck, other, unspecified) were taken from the TCGA clinical annotations. A total of 443 specimens from 441 patients were included in the analysis as 441 clusters (78 primary tumors, 221 regional lymph node metastases, 73 regional skin metastases, 68 distant metastases and 3 samples of unspecified type). Age was missing for 8 samples; these samples were not excluded from the Spearman correlation analyses but were excluded from the ordinary least squares regression analyses.

We performed similar analyses in a second, independent cohort (63), in which biopsies from patients with advanced melanoma were collected before and during nivolumab (anti-PD-1) treatment (GEO accession GSE91061). We used the raw read counts per gene provided by the authors. We converted raw read counts to counts per million (CPM) by dividing each gene by the total counts of its sample and multiplying by 10^6, then log2-transformed as log2(CPM + 1). The data contain 109 biopsies from 65 patients (51 pre-treatment and 58 on-treatment). One on-treatment biopsy (Pt32) was excluded before analysis because it was an extreme outlier: it separated from all other biopsies in a principal component analysis of the 2,000 most variable genes. Its profile was dominated by transcripts for inflammatory factors (IL8 alone accounted for approximately 12% of reads) and it had fewer transcripts for known melanoma markers (*SOX10, MLANA, PMEL*) than any other samples in the database. The remaining 108 biopsies from 64 patients (51 pre-treatment and 57 on-treatment; 43 patients with both) were analyzed together for the Spearman correlation, irrespective of treatment time point or response, or as 64 clusters for the Ordinary Least Squares regression (OLS). Age, sex and biopsy site were not available in the files we analyzed.

The NK cell-infiltration score was determined based on 20 genes that are expressed by NK cells (*XCL2, XCL1, PRF1, NKG7, NCR1, KLRK1, KLRF1, KLRD1, KLRC3, KLRB1, KIR2DL4, IL2RB, IL18RAP, GZMH, GZMB, GZMA, FASLG, CTSW, CD244* and *CD160*) (62). Expression values were log2-transformed (log2(RSEM + 1) for TCGA or log2(CPM + 1) for Riaz et al. (63)). The NK cell-infiltration score of each sample was calculated as the mean z-score of the NK cell signature genes. All 20 genes were measured in TCGA-SKCM and 18 were measured in the Riaz et al. data (KLRK1 and KIR2DL4 were not detected). The core Fe-S assembly score comprised 17 genes that are necessary for Fe-S cluster assembly in mitochondria (*NFS1, LYRM4, ISCU, FXN, HSPA9, HSCB, GLRX5, NFU1, BOLA3, ISCA1, ISCA2, IBA57, NUBPL, FDX1, FDX2, FDXR* and *NDUFAB1*). The 4’-phosphopantetheinylation score comprised 6 genes that are necessary for 4’-phosphopantetheinylation of ACP (*AASDHPPT, NDUFAB1, COASY, PANK1, PANK2* and *PANK3*). For the correlation plots, the x-axes show the log2-transformed expression of the individual gene (*AASDHPPT, NDUFAB1* or *NFS1*) or the gene-set score in each specimen. Analysis was performed using Python 3.13 with pandas 3.0.5, SciPy 1.18.1 (spearmanr), and statsmodels 0.15.0 (OLS with cluster-robust covariance; multiple comparisons adjustments with method fdr_bh).

### Statistical methods

Mice were allocated to experiments randomly and samples processed in an arbitrary order, but formal randomization techniques were not used. No formal blinding was applied when performing the experiments or analyzing the data. Prior to analyzing the statistical significance of differences among treatments, we tested whether the data were normally distributed and whether variance was similar among treatments. To test for normal distribution, we performed the Shapiro–Wilk test when 3≤n<20 or the D’Agostino Omnibus test when n≥20. To test if variability significantly differed among treatments we performed *F*-tests (for experiments with two treatments) or Levene’s median tests (for more than two treatments). When the data significantly deviated from normality or variability significantly differed among treatments, we log2-transformed the data and tested again for normality and variability. If the transformed data no longer significantly deviated from normality and equal variability, we performed parametric tests on the transformed data. If log2-transformation was not possible or the transformed data still significantly deviated from normality or equal variability, we performed non-parametric tests on the non-transformed data.

If applicable, we always used two-sided statistical tests. To assess the statistical significance of a difference between two treatments, we used Student’s *t*-tests (when a parametric test was appropriate) or Mann-Whitney tests (when a non-parametric test was appropriate). Multiple *t*-tests or Mann-Whitney tests were followed by Holm-Sidak’s multiple comparisons adjustments. To assess the statistical significance of differences between more than two treatments, we used ordinary one-way or two-way ANOVAs (when a parametric test was appropriate) followed by Dunnet’s or Sidak’s multiple comparisons adjustments, Welch’s one-way ANOVA followed by Dunnett’s T3 multiple comparisons adjustments (when data are normally distributed but unequally variable), or Kruskal-Wallis tests (when a non-parametric test was appropriate) followed by Dunn’s multiple comparisons adjustments. Multiple comparisons were adjusted per melanoma cell line as a family where applicable, or among multiple cell lines when there were two treatments per cell line.

To assess the statistical significance of differences between time-course data, we used nparLD (75), a statistical tool for the analysis of non-parametric longitudinal data, followed by the Benjamini-Hochberg’s False Discovery Rate (FDR) method for multiple comparisons adjustments. All statistical analyses were performed with Graphpad Prism 10.6.1 or R 4.5.2 with the stats, fBasics, car, or nparLD packages.

Sample sizes were not pre-determined based on statistical power calculations but were based on our experience with these assays. For assays in which variability is commonly high, we typically used n>10. For assays in which variability is commonly low, we typically used n<10. No data were excluded, except for the outlier from Riaz et al. (63); however, mice sometimes died during experiments, presumably due to the growth of metastatic tumors. In those instances, data that had already been collected on the mice in interim analyses were included (such as subcutaneous tumor growth measurements over time) even if it was not possible to perform the end-point analysis of metastatic disease burden due to the premature death of the mice.

## Data availability

Data are available from the corresponding author upon reasonable request. DNA sequencing data are available from the National Center for Biotechnology Information (NCBI) BioProject ID: PRJNA1489674.

